# A daisy-chain gene drive successfully invades cage populations of the urban malaria vector *Anopheles stephensi*

**DOI:** 10.64898/2026.12.16.774504

**Authors:** Joshua X. D Ang, Serafima Davydova, Lewis Shackleford, Alexander Dodds, Jack M . Aked, Eunice Adedeji, Jake T Creasey, Morgan Mckee, James C. Y Luk, Joshua Southworth, Katherine Nevard, Mireia Larrosa-Godall, Estela Gonzalez, Sebald A. N Verkuijl, Michelle A. E Anderson, Luke Alphey

**Affiliations:** Department of Biology, University of York, York, YO10 5DD, UK; York Biomedical Research Institute, Department of Biology, University of York, YO10 5DD, UK; The Pirbright Institute, Pirbright, GU24 0NF, UK; Francis Crick Institute, 1 Midland Rd, London, NW1 1AT, UK; Animal and Plant Health Agency, Woodham Lane, Addlestone, Surrey, KT15 3NB, UK; Department of Life Sciences, Faculty of Natural Sciences, Imperial College London, London, SW7 2AZ, UK

**Keywords:** Gene drive, malaria, mosquito, CRISPR/Cas9, daisy-chain drive

## Abstract

The major urban malaria vector, *Anopheles stephensi*, recently invaded Africa, threatening malaria control across the continent. Gene drive technologies offer an attractive genetic alternative to the population control methods currently employed. Despite their effectiveness in the lab environment, classic autonomous homing gene drives continue to face a plethora of regulatory, environmental and ethical obstacles. ‘Daisy-chain’ drives (DCDs) are a ‘self-exhausting’ local-drive variant of the autonomous homing gene drives, closely related in molecular mechanism but with spread and persistence tunable by design. As previous mathematical modelling has demonstrated, this provides both geographic and temporal control. In this study, using *An. stephensi*, we constructed the first functional mosquito DCD system, comprising three elements, each sequentially driving the next. Population cage studies using triple-heterozygotes induced the propagation of the topmost cargo element from seeding frequencies of 15% and 40%, demonstrating drive function. At the higher release rate, the cargo element increased to 94.4% carrier frequency, despite significant associated fitness cost, cumulatively reflective of high homing rates for each element of the chain. Given the urgency for effective population management of *An. stephensi*, and the lack of readily available tools, this DCD system represents a major step towards the deployment of self-exhausting, ‘local’ gene drives in the field.

## Introduction

Malaria caused over 600,000 deaths in 2024, the vast majority of which were children under the age of five ^1^. Progress in reducing this burden has stalled since 2015, or even reversed. This falls far short of the malaria containment goals of the Global Technical Strategy for Malaria 2016-2030, even with the incorporation of newer approaches, including the introduction of the RTS,S/AS01 vaccine ^2,3^. *Anopheles stephensi* is a major malaria vector of South Asian origin, capable of transmitting both *Plasmodium falciparum* and *Plasmodium vivax* ^4^. Unlike the major African malaria vectors, which are predominantly rural, *An. stephensi* is well adapted to urban environments. If left unchecked, the species is predicted to invade African cities with over 126 million inhabitants ^5^. Consistent with that prediction, its distribution has rapidly expanded westward into East Africa and beyond, detected as far as Nigeria and Ghana within the last decade ^6–8^. Previous progress in reducing transmission was largely based on the use of insecticides, via impregnated bednets or indoor residual spraying ^9,10^, but such methods are threatened by insecticide resistance in *An. stephensi* as well as in native vector populations ^11,12^. Resistance aside, despite its relative cost-effectiveness, the use of insecticides is linked to off-target effects, ecosystem destruction and broader environmental deterioration ^13,14^. Cumulatively, this reinforces the urgency for developing sustainable, accessible, and efficient *An. stephensi* population management tools and strategies.

Genetic biocontrol represents a new frontier in this space, and the field has now advanced to a point where genetic systems can be engineered across a spectrum of duration of the effect (persistence) and capability to disseminate beyond the area of release (spatial spread) ^15^. At one end of each of these spectra, with the least persistence and spatial spread, mass release of engineered sterile males has suppressed *Aedes aegypti* populations in urban environments and is being attempted for *An. stephensi* in Djibouti ^16–18^. At the other end of the spectrum, homing gene drives (HGDs) have been proposed as potentially providing sustained, species-wide vector control whilst requiring far fewer modified mosquitoes to be released than for methods involving sterilised males ^19^. HGDs bias inheritance in their favour, allowing preferential inheritance of engineered heritable traits with vastly more efficient dissemination into wild populations than can be achieved by simple mass release. HGDs rely on ‘homing’, wherein a specific endonuclease, such as CRISPR/Cas9, generates a double-strand break opposite the transgene in the germline of transgene heterozygotes; homology-dependent repair copies the transgene into the break, increasing the representation of the transgene in the gamete pool ^20,21^. The initial CRISPR/Cas9-based *Anopheles gambiae* and *An. stephensi* HGDs were designed to be self-propagating, harbouring both the Cas9 and guide RNA (gRNA) components in a single cassette ^22,23^. Upon release, such autonomous HGD systems are expected to swiftly propagate through populations of the target mosquito species ^24–26^. Within such frameworks, one could engineer HGDs to deplete vector populations, e.g. targeting a gene essential for female-specific development ^27,28^. Alternatively, or perhaps simultaneously, engineered traits for reduced vector competence could be spread to reduce transmission without substantially affecting mosquito numbers ^29,30^. Various prototype versions of such HGDs have been demonstrated to attain near-perfect inheritance (i.e. 100%) of the desired transgene from transgene heterozygotes in both *An. gambiae* and *An. stephensi* ^26–34^.

Due to their strong self-propagating nature, autonomous HGDs likely have the lowest deployment costs amongst the currently proposed genetic biocontrol systems, at least in terms of the number of mosquitoes needing to be released ^17,35–39^. However, this same ability to invade populations from very low release numbers means autonomous HGDs face a plethora of environmental, regulatory and ethical concerns. These include potential migrations beyond target populations and irreversible effects on wider ecosystems ^40,41^. Indeed, transboundary movement and reversibility have consistently emerged as key considerations of concern among African stakeholders ^42–45^.

To overcome these issues, one might prefer, at least initially, a self-exhausting drive that would have minimal spread beyond the target population, causing its eventual decline, i.e. a self-limiting, local drive ^24^. These various properties can derive from a non-driving element, on which the driving ability of other elements depends; this non-driving element thus acts as a ‘tether’ or ‘licensing factor’ for the drive. Split HGDs, wherein Cas9- and gRNA-expressing cassettes are supplied as separate transgenes with only one of them homing, represent a simple example, offering more localised population control ^20^ (Fig. 1). However, this design requires much larger release numbers. A ‘daisy chain drive’ (DCD) links multiple split drives into a chain, each amplifying the spread of the next to provide superior drive performance whilst retaining the essential self-exhausting nature ^46–48^ (Fig. 1). Designed for transient, local but effective population control, DCD systems will likely face fewer regulatory turbulences and better public acceptance than autonomous HGDs.As with any multi-element system, increasing complexity introduces additional potential points of failure. This was evident in a previous attempt to develop a DCD ^48^ in the model dipteran *Drosophila melanogaster,* where the combined effects of substantial fitness costs and low homing efficiencies across multiple elements resulted in drive failure, casting doubt on the feasibility of this design. Here, however, we describe the successful development of a three-element DCD in the major urban malaria vector *An. stephensi,* following the resolution of similar challenges to those encountered in *D. melanogaster*. The compiled DCD exhibited high homing rates of the A element (97.0% inheritance) and B element (99.8% inheritance), with the C element non-homing, as per design. Under cage conditions, with single 15% and 40% releases of A/B/C element triple-heterozygotes, A element carrier frequency increased to 74.1% and 94.4%, respectively. Through simulations, we explore the performance of the drive, deducing that relative fitness may significantly influence the observed patterns of A element propagation. These results demonstrate that a multi-element DCD can achieve robust drive performance in a major malaria vector, providing a framework for the development of self-limiting and spatially restricted gene drives for vector control.

**Fig. 1.**
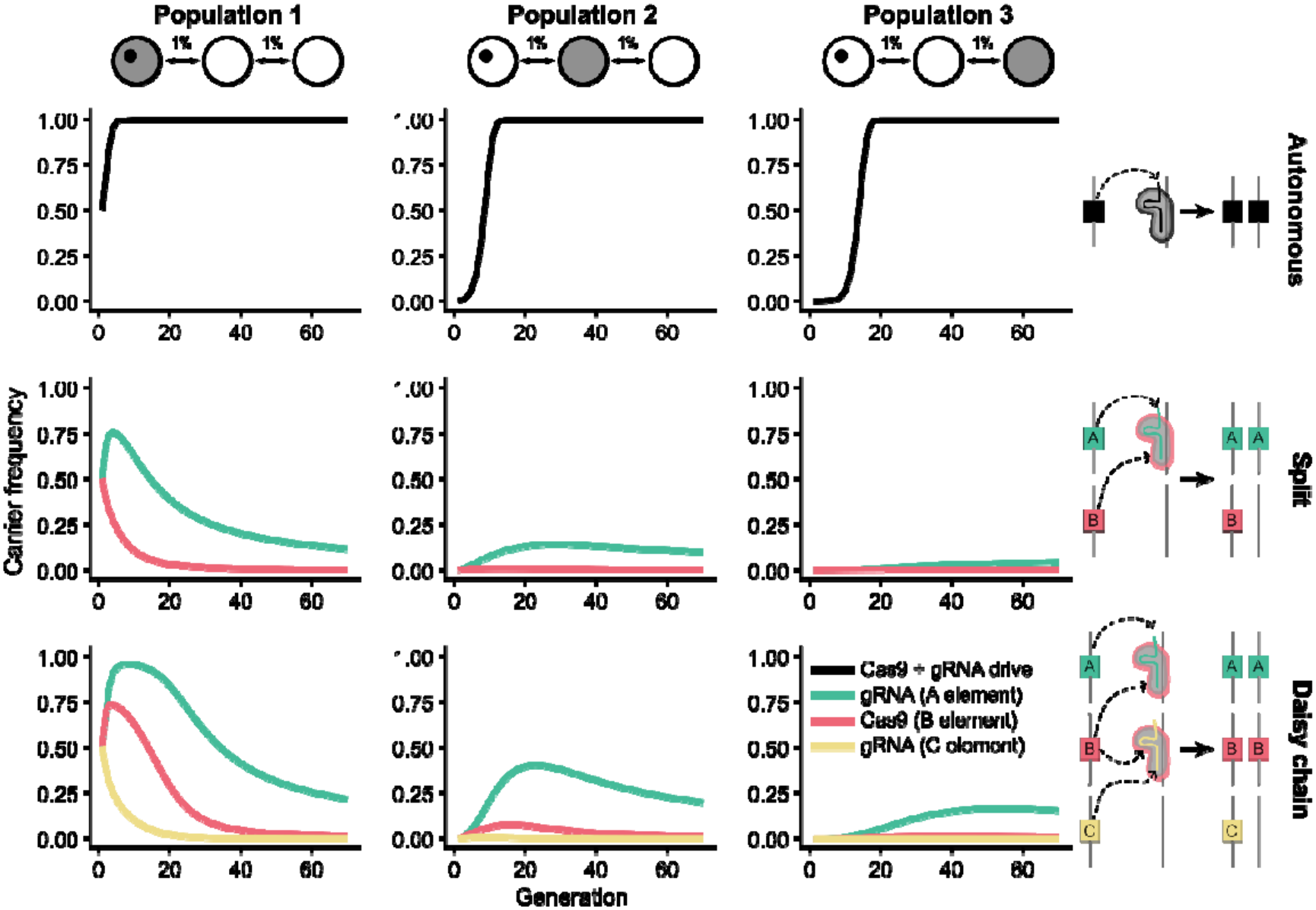
Comparison of autonomous, split and daisy chain drive architectures with respect to persistence and spatial confinement. Simulated carrier frequencies over 70 generations for three homing gene drive (HGD) architectures (rows: autonomous HGD, split HGD, daisy chain drive (DCD)) seeded into a three-population chain connected by 1% reciprocal migration each generation (columns: release population, adjacent population, furthest population). All populations are simulated simultaneously, with migrants exchanged at the gamete stage every generation. Drive elements are shown with distinct colours, with one legend key per element shared across architectures: the global drive carries a single Drive element at locus A (black); the split drive carries a gRNA targeting locus A (gRNA^A^) at locus A (green) and a Cas9 at locus B (red); and the DCD carries a gRNA^A^ at locus A (green), a Cas9 at locus B (red), and a second gRNA targeting locus B (gRNA^B^) at locus C (yellow). All architectures were initialised with a 50% heterozygous release into the release population at generation 1; the other populations received only migrants.

## Results

### Optimisation of DCD elements

We generated three separate *An. stephensi* transgenic strains, comprising the A, B, and C elements, each with a different fluorescent marker. The A element contained a gRNA targeting its own integration site, whilst the C element expressed a gRNA targeting the insertion site of the B element. The middle B element harboured a Cas9-expressing cassette. The DCD system described here is a third iteration of such a three-element design. Our first two DCD versions were plagued by poor homing and/or high fitness costs attributed to the A and B elements ^49–51^ (Fig. S1-S3, Table S1). Relative to these attempts, our targeted improvements were i) elevated homing efficiencies at the homing-capable loci; ii) reduced rates of functional resistance formation; and iii) minimal fitness costs from each of the three elements. Here, our A and B elements, intended for homing, were inserted via site-specific recombination into *cardinal* (*cd*) and *kynurenine hydroxylase* (*kh*) loci, respectively (*cd*^U6C-recoded-v2^ and *kh^zpg^*^-Cas9^, Fig. 2A). Hoping to produce fitness-neutral A and B elements, we recoded the 3’ ends of the *cd* and *kh* genes using corresponding sequences from the *An. gambiae* homologues, aiming to restore function of these genes while altering (‘recoding’) the sequence around the cut sites. The non-homing C element was generated through *piggyBac*-mediated integration (*U6-C*-*kh* sgRNA).

**Fig. 2.**
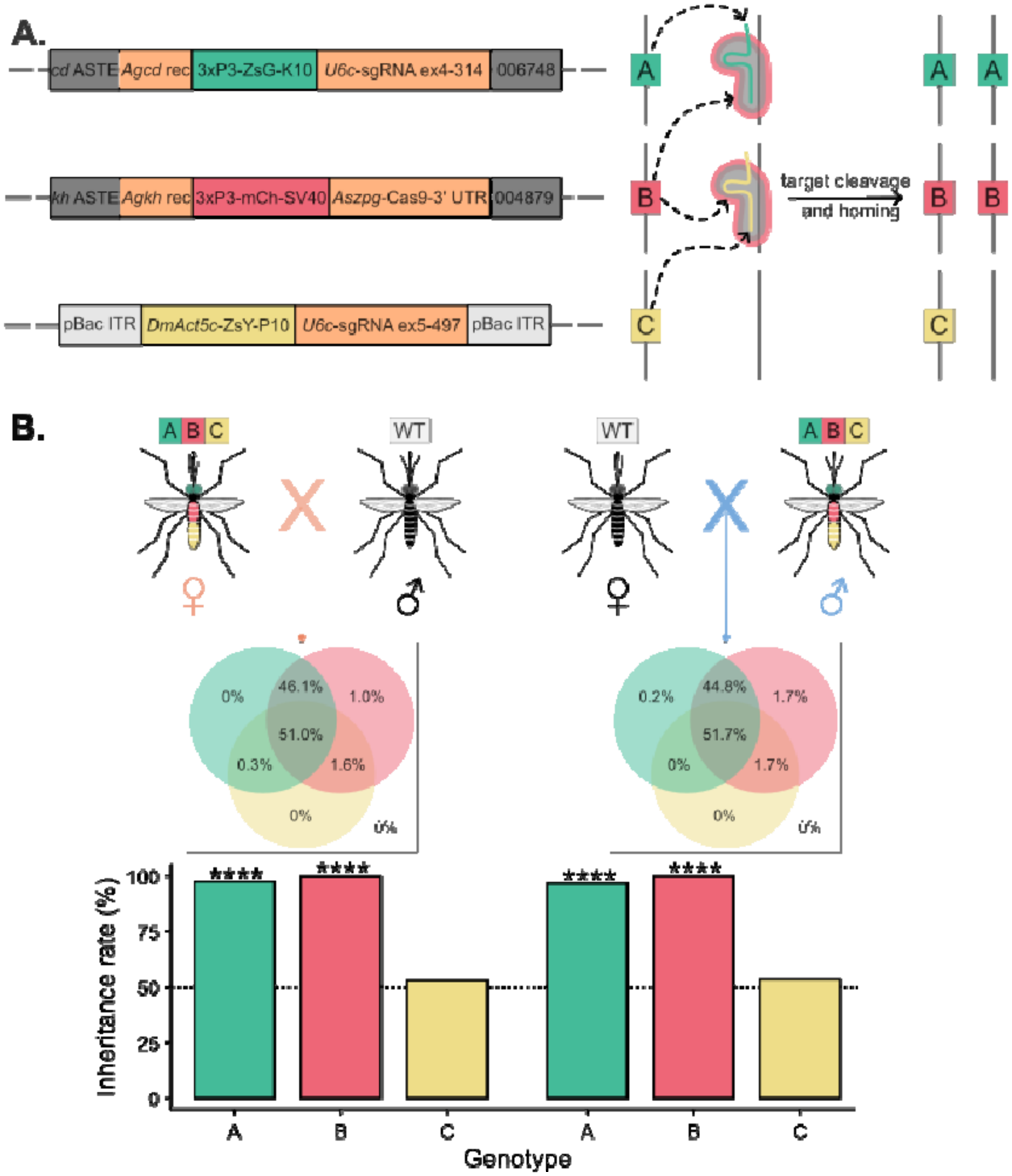
Daisy drive configuration. **A.** Schematic representation of the DCD elements. The A element, the top link in our ‘daisy’ chain, was inserted into *cardinal* (*cd*, ASTE006748), forming *cd*^U6C-recoded-v2^ (AGG2789). Aiming to generate a neutral insertion site by avoiding gene disruption, we recoded the 3’ end of the endogenous *cd* gene using a corresponding sequence from the *Anopheles gambiae cd* homologue (AGAP003502). The A element also contains a *3xP3-ZsGreen* fluorescent marker and an sgRNA targeting its own *cd* insertion site. The *zero population growth* (*zpg*)-Cas9-harbouring B element (*kh^zpg^*^-Cas9^, AGG2481) was similarly integrated into *kynurenine hydroxylase* (*kh* or *kmo*, ASTE004879), again recoding with *An. gambiae* sequence ^31^ (from AGAP005948), together with a 3xP3-mCherry fluorescent marker. For the non-homing C element, we used *piggyBac*-mediated transposition, retaining a single autosomally linked insertion line for downstream assessments. The C element *piggyBac* cassette included a *DmAct5c-ZsYellow* fluorescent marker and an sgRNA targeting the B element integration site (*U6-C*-*kh* sgRNA, AGG2127). **B.** A/B/C element triple-heterozygotes were crossed to wild-type (WT) (SDA-500). Phenotypic distributions of F_2_ offspring (female ABC parent n = 382; male ABC parent n = 538), collected in pools, are shown as Venn diagrams and corresponding bar charts. Fisher’s exact test significance of A and B element inheritance against C element inheritance is indicated as follows: *p*<0.0001****.

### Highly efficient homing of A and B elements

We explored the homing ability of our new DCD elements in male and female germlines by crossing A/B/C element triple heterozygotes with wild-type (WT) and analysing the inheritance of each element. The C element was inherited at approximately 50%, as expected for this non-homing element (52.9-53.4%; binomial tests: *p* = 0.1312-0.2826). In contrast, the overwhelming majority of offspring inherited A (96.7-97.4%) and B (99.7-99.8%) elements (Fig. 2B).

We then examined the effect of deposition of Cas9 into embryos, as this can reduce homing efficiency and fitness, and facilitate resistance ^22,23,52,53^. We established bidirectional crosses between the homing element pairs, A/B and B/C and examined inheritance rates from the resulting male and female double-heterozygotes. The homing elements were inherited at a mean minimum of 94% across the eight crosses (Fig. S4). No statistically significant differences in homing-capable element inheritance rates were detected between these eight F_2_ populations irrespective of the sex of the Cas9-bearing parent (A element inheritance_AB cross_ ANOVA: *p* = 0.455, F = 0.878; B element inheritance_BC cross_ ANOVA: *p* = 0.542, F = 0.718, Fig. S4). We thus concluded that maternally contributed Cas9, if present, did not negatively affect homing efficiency.

### A and B element carriers are viable and fertile

Fitness is a key aspect of such genetic systems, and a potential vulnerability of DCDs due to a large number of necessary components, each of which may contribute to a cumulative fitness cost. Given the severe fitness cost of our previous A elements that disrupted *cd* ^51^ (Fig. S3, Table S1), we investigated our recoded-rescue design, *cd*^U6C-recoded-v2^, by crossing heterozygotes together and looking for deviation from the expected 75% transgenics in the offspring. We observed no such difference at the three monitored life stages (74.2-74.9%; binomial tests: *p* = 0.8384-1.000; Fig. 3A). Next, we explored the reproductive fitness of the *cd*^U6C-recoded-v2^ A element (Fig. 3, Table S2). We detected a significant reduction in the proportion of WT females that laid eggs after exposure to homozygous males, relative to those mating with WT males (70% of WT rate, Fisher’s exact test; *p* = 0.0005359; Fig. 3D). Homozygotes, but not heterozygotes, additionally laid fewer eggs than their non-transgenic sibling controls (*z* = 3.00, *p* = 0.003; Table S2). Conversely, no such differences were uncovered between hatching rates of crosses by genotype (*z* =-0.131-1.35, *p* = 0.18-0.90; Table S2). Altogether, this represented a dramatic improvement over our earlier *cd*-based A elements ^51^ (Fig. S3, Table S1). The equivalent assessment of the *kh^zpg^*^-Cas9^ B element was conducted independently and has been published previously ^50^. There, we identified only minimal recessive fitness costs – a major improvement over our previous integral *zpg* Cas9-expressing B element ^49^. Altogether, the rescue-based designs of both transgenes were associated with substantially improved fitness.

**Fig. 3.**
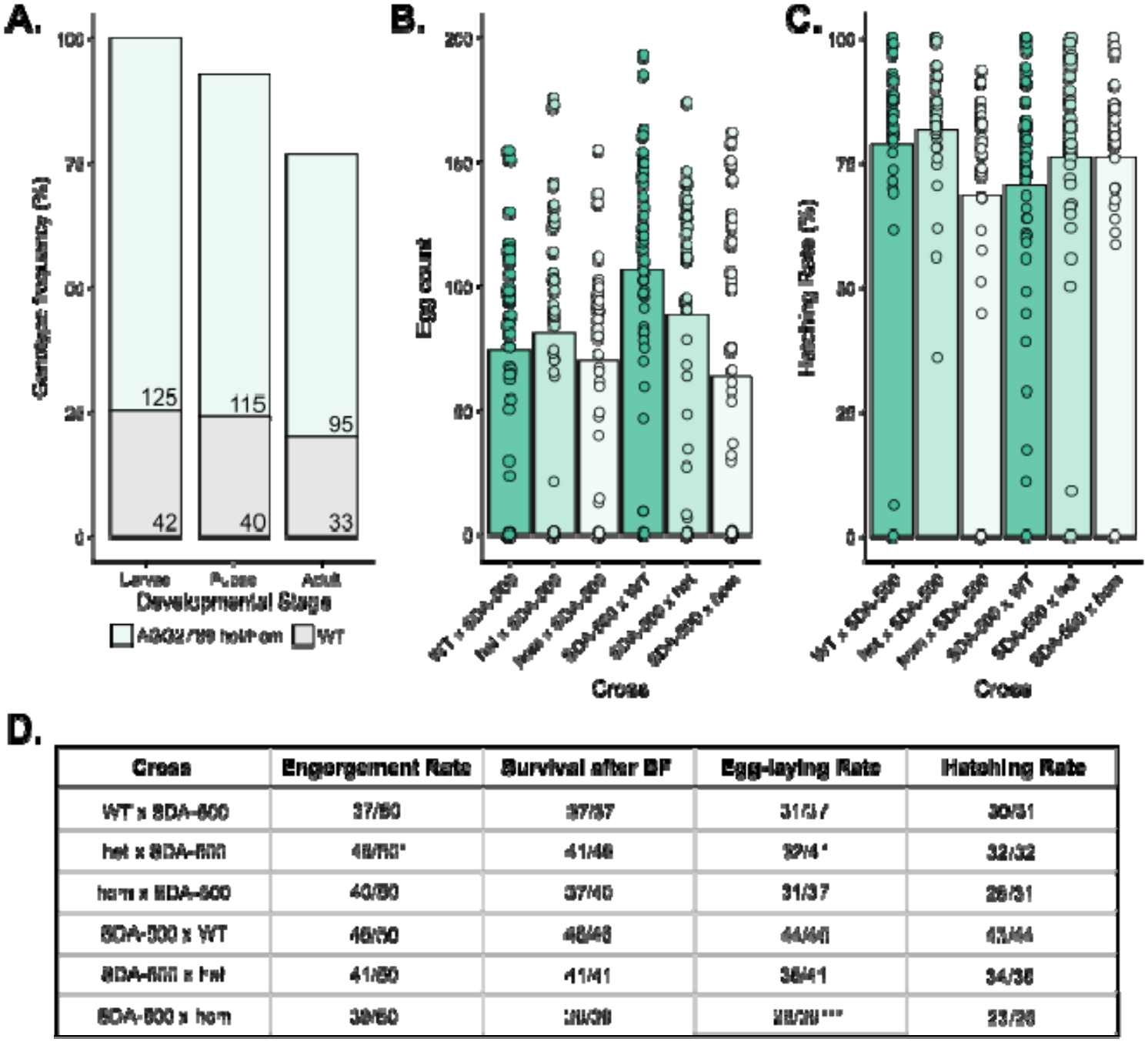
The fitness of the DCD A element *cd*^U6C-recoded-v2^. **A.** Homozygous viability of the *cd*^U6C-recoded-v2^ (AGG2789) strain was assessed through a pooled cross of heterozygous siblings. The survival of the resulting mixed transgenic and non-transgenic (WT) offspring was monitored until adulthood. No statistically significant differences between observed and expected frequencies of transgenics were determined via binomial tests. **B-D.** A fertility-fecundity assay was performed using homozygous and heterozygous *cd*^U6C-recoded-v2^ (AGG2789) individuals outcrossed to the ancestral SDA-500 strain. Reciprocal crosses of their non-transgenic siblings serve as controls. Egg counts (**B**) and corresponding egg-hatching (**C**) rates were recorded for individual females. **B-C.** Points represent egg counts and egg-hatching rates of individual females, whilst bars represent mean values. **D.** Cumulative itemisation of all stages between cross-establishment and egg hatching from the fertility-fecundity assay (female x male). Non-contributing females were removed from each subsequent experimental stage. Statistical significance was established using pooled Fisher’s exact tests against WT controls, indicated as follows: *p*<0.05*, *p*<0.001***.

### A complete DCD

Encouraged by the outcomes of the homing and fitness assessments, we seeded cages with 100% A/C element double-heterozygotes. In the absence of the Cas9-bearing B element, these cannot home, providing a more holistic view of fitness than the life history analyses detailed above, though giving less information about where any costs may arise. In these cages, the proportions of the individuals carrying at least one A and/or C element (‘carrier frequency’) declined gradually, to respective means of 28% and 35% at F_10_, indicating associated reductions in fitness (Fig. 4). Concurrently, we initiated population-cage trials of the complete DCD system, introducing 15% and 40% A/B/C element triple-heterozygotes into triplicate cages totalling 100 males and 100 females each (Fig. 4). We released male and female triple-heterozygotes. This represents the effect of a single-sex release of triple-homozygous males at the same proportion in the previous generation. In the 40% A/B/C element triple-heterozygote release cages, A element carrier frequencies rose swiftly to a mean of 94.4% at F_3_, then gradually declined. In the 40% cages, the B element carrier proportion initially resembled that of the A element, rapidly increasing to a mean of 91.5% at F_3_, but then remained high, with a mean maximum of 94.4% in F_9_. As expected, the non-driving C element decreased, detectable in two cages at F_10_, but eliminated in the third at around F_8_. The 15% cages saw a slower increase of A and B elements, with the A element reaching a mean of 74.1% at F_9_, and the B element a mean maximum of 59.7% at F_6_ (Fig. 4). We additionally conducted simulations using a pre-established framework to simulate the DCD potency and A/C element performance across cage populations, fitting the model to our observations ^47^. From this, we estimated homozygous fitness costs of 50% and 25% for A and C elements, respectively.

**Fig. 4.**
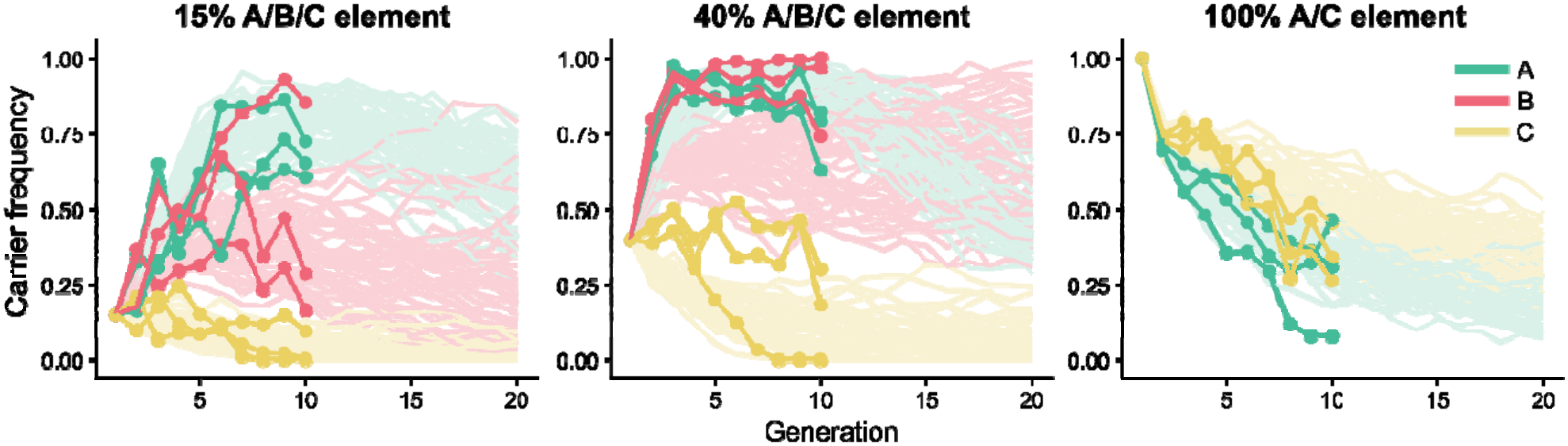
Dynamics of DCD in multi-generation cage experiments. A/B/C element triple-heterozygotes were released into triplicate cages at either 15% or 40% frequencies. As a non-homing control, A/C element double-heterozygotes were introduced into triplicate cages at 100% frequency. Cage trial experimental measurements, conducted for 10 consecutive generations in biological triplicates, are overlaid over stochastic simulations as connected points represented in bolder colours. Stochastic simulations (50 replicates per scenario, faded lines, *N* = 200) of carrier frequency of the top element gRNA^A^ locus (A, green), the Cas9 locus (B, red) and the bottom element gRNA^B^ locus (C, yellow) for the two experimental and one control release scenarios. Simulations were fitted to the transgene carrier-frequency data only. Generations on the x-axis are discrete and non-overlapping.

Though homing rates are high, they are not strictly 100%. Non-homed alleles are expected to be either WT (uncut or perfectly repaired) or indels from end-joining. Such indels are typically cut-resistant due to altered sequence around the cut site, which is also the gRNA recognition sequence ^54,55^. These may be conceptually classified into cut-resistant but functional alleles of the target gene (*cd*, *kh*) called r1, or cut-resistant and non-functional r2 alleles. Though both types can slow the spread of a gene drive, r1 alleles are much more problematic ^54,55^. To investigate whether cleavage-resistant r1/r2 non-transgene alleles emerged, we manually screened all F_10_ pupae for fluorescence and eye colour, then analysed the A and B element loci across all individual adults from the 40% cages by PCR and sequencing. At the *kh* B element locus, we identified only 10 red-eyed mosquitoes lacking the B element from 64 successfully amplified samples, across which transgene homozygotes predominated. After sequencing, we found no non-WT reads, where non-transgene-containing alleles were largely or entirely non-WT sequences. Importantly, in all three cages, we discovered a 320T>C single-nucleotide polymorphism (SNP) at the gRNA target site. This synonymous SNP is identical to the single SNP present in the sgRNA recognition sequence in the A element *An. gambiae*-derived recoding, and absent from the ancestral WT strain. The 320T>C-containing *cd* alleles were readily distinguished from the transgene itself by the absence of the multitude of downstream SNPs unique to the *An. gambiae* recoding used in the A element. We concluded that this SNP arose as a consequence of partial homing from the transgene, independently in each experimental cage. This hypothesis is strongly supported by the presence of additional *An. gambiae*-derived downstream SNPs (∼500-600 bp) across 320T>C-containing *cd* alleles in a single 40% cage (Source Data File). Given the preponderance of the 320T>C SNP sequence amongst all genotypes at F_10_, we further analysed the *cd* alleles from 20 randomly sampled individuals from F_1_, F_3_ and F_5_ generations in all nine experimental and control cages. The 320T>C SNP was not detected in the A/C element control cages, further suggesting that Cas9-mediated partial homing was responsible for its generation in the 15% and 40% cages. Conversely, although not detected in the F_1_ in 15% and 40% experimental cages, the 320T>C SNP was subsequently detected in F_3_ and F_5_ at a maximum of 13.1% of total reads in a single 20-mosquito sample (Source Data File). Its eventual increase in frequency by F_10_ suggests selection in its favour over the WT *cd* allele through cut resistance, and possibly over the A element itself because of higher fitness (Source Data File). If Cas9-inflicted cleavage were to occur across either the identical gRNA target sequences within the transgene or the 320T>C-containing *cd* allele, the indels resulting from end-joining-mediated DNA repair would correspondingly increase in frequency by F_10_, as would the mutant pink eye phenotype in non-drive individuals. Taken together, we conclude that the associated fitness costs and presence of a putative r1 allele impeded the performance of the DCD upon release. Remarkably, despite the presence of this 320T>C-containing *cd* allele, the A element persisted across all six triple-heterozygote release cages.

## Discussion

Low-threshold autonomous ‘global’ HGDs have enormous potential for species-wide control of major pests such as *An. gambiae*. Realising HGD potential is, however, challenged by issues of multi-country regulatory and public approval as well as technical issues relating, in part, to the difficulty of ‘recall’ of such elements. Though many ‘local’ HGD designs have been proposed, few have been accomplished in major pest species. Here we provide a first demonstration of a DCD, a local, self-exhausting HGD design, in the invasive malaria vector *An. stephensi*. Given that the molecular basis underpinning DCDs closely resembles autonomous HGDs, future testing and deployment of these self-limiting drives may provide further insights and technical and regulatory precedents for HGDs at large.

An ideal DCD would have i) elements with modest fitness costs, ii) high homing efficiencies for elements intended to home and iii) rare to no formation of resistant alleles. Zero fitness cost would maximise inheritance bias but compromise the drive’s self-limiting aspect. In practice, however, truly zero fitness cost is not a requirement, and also generally unachievable in this context. With our homing-capable A and B elements, we hoped to generate relatively neutral insertions into previously well-characterised genes. To that end, we selected *cd* and *kh,* as both have been used successfully in *An. gambiae* or *An. stephensi* as integration sites for transgenes, including autonomous and split HGD cassettes ^22,31,49,56–58^. The initial A elements based on disruption of *cd* function produced unexpectedly high fitness costs ^51^, as also seen for *kh* ^58^. This stands in contrast to the previous autonomous *An. gambiae* GD based on *cd* disruption, in which no obvious homozygous fitness costs were observed ^56^. In the present *An. stephensi* work, however, the final rescue-based *cd*^U6C-recoded-v2^ A element performed much better than its predecessors, seemingly restoring gene function. The *kh*-based *kh^zpg^*^-Cas9^ B element incorporated into the final DCD was similarly based on 3’ partial gene recoding used in this species previously ^31^. Homozygotes for both homing-capable elements possessed a WT eye phenotype, implying gene function, and the fitness cost of the A element was reduced.

Homing of both A and B elements in the presence of the preceding element of the chain was very high and not discernibly affected by maternal deposition, with >96 and >99% inheritance, respectively (Fig. 2). Satisfied with homing and fitness alike, we conducted cage experiments. Therein, through modelling, we estimated a homozygous *cd*^U6C-recoded-v2^ A element fitness cost of 50%, considerably higher than indicated from our earlier reproductive fitness assessments, implying other factors may be affected. Even so, the A element successfully propagated upon release at both 15 and 40% A/B/C element triple-heterozygote release frequencies. This result is even more striking because cut-resistant alleles were observed at the *cd* locus, including a putative r1 allele likely derived from the engineered A element itself. Meanwhile, the lower fitness cost of the *kh^zpg^*^-Cas9^ B element and the lack of r1 events at this locus may explain its superior performance in terms of biasing inheritance, particularly in the 40% cages. Altogether, though these prototype elements performed well, improvements may still be envisioned. Reduced fitness cost of each element would improve A element inheritance bias after release and limit the selective advantage of cut-resistant alleles. Multiplexed guides and reduced sequence similarity between the recoded and endogenous sequences should greatly reduce the formation of r1 alleles. Indeed, we have previously shown that multiplexed guides can effectively overcome resistance in *An. stephensi* ^59^. Longer DCDs, i.e. additional elements beyond the three used here, may reduce release numbers needed, though at the cost of increased complexity and, perhaps, fitness costs.

To be useful, a gene drive must spread a desired trait, e.g. to reduce the vectorial capacity of the target mosquito population. The DCD design demonstrated here permits functional ‘cargo’ additions to the topmost A element. For population suppression, a fitness-reducing trait would be propagated to diminish the reproductive potential of the target population. Population suppression DCDs may prove more challenging to establish, as the intended effect on fitness and reproduction will impact drive propagation ^48^. Alternatively, for population modification, an anti-*Plasmodium* effector would be linked to the drive. Both approaches have been extensively explored for autonomous HGDs, to which DCDs are closely related ^28,29,31,32,34^. In principle, anti-*Plasmodium* cargo could be added to the A element described here with little anticipated effect on drive performance. With an optimal effector, the A element carriers would then be unable to transmit the parasite. In either case, additional modelling would be necessary to predict the entomological and epidemiological impact of any potential release scenario(s).

DCDs, though requiring somewhat more complex molecular biology than autonomous HGDs, present several clear potential benefits. Mosquito DCD systems, the feasibility of which has been demonstrated in this study, may provide an intermediate between traditional self-limiting genetic biocontrol strategies such as sterile insect technique (SIT) and ‘global’ autonomous HGDs ^20^. Their local and self-limiting nature allows field release trials of limited duration and spatial scale to be envisioned. More significantly, the development of powerful mosquito control tools with tunable genetic persistence would enable local communities and decision-makers to choose what best suits their local needs.

## Methods

### An. stephensi rearing

The *An. stephensi* SDA-500 (WT) strain and all transgenic strains were maintained in an insectary-based climate-controlled room at 28℃, 80% RH, and a 14:10 hr day: night cycle. Larvae were reared in reverse osmosis (RO) water. Neonate larvae were fed with resuspended Seramicron (Sera), whilst the later instars were provided with fish food pellets (ExtraSelect, Su-Bridge Pet Supplies Ltd). Adults were offered 10% sucrose solution *ad libitum*. Upon maturation, defibrinated horse blood (TCS) was provided as a blood meal using Hemotek (Hemotek, Inc) devices. Mosquito work was approved by the Biotechnology and Biological Sciences Research Council (BAGMSC) at the Pirbright Institute and/or the Biological Agents Safety Committee (BASC) at the University of York.

### Construct design and generation

The *piggyBac* C element (*U6-C*-*kh* sgRNA, AGG2127 and *U6-C*-3’ *zpg* sgRNA, AGG2129) plasmids were built using the NEBuilder HiFi DNA Master Mix (New England Biolabs). Specifically, a pre-synthesised plasmid containing *piggyBac* flank sequences and a *DmAct5C-ZsYellow-P10* fluorescent marker served as a backbone for the insertion of either *kh* sgRNA (5’-GATGGTTCCGTTCTACGGGC-3’; AGG2127) or 3’ *zpg* sgRNA (5’-TCCGGAAGGATTCGTTGAGG-3’; AGG2129)-expressing cassettes. In both cases, the pre-synthesised gRNA components were expressed by the *An. stephensi U6-C* promoter. The homology-directed repair (HDR) B element plasmids (*kh^zpg^*^-Cas9^, AGG2481; *zpg*^C’Cas9^, AGG1590) were likewise assembled using the NEBuilder HiFi DNA Master Mix (New England Biolabs), as reported previously ^49,50^.

The DCD_v1 HDR A element (*cd*^7SK^, AGG1759) expressing an *An. stephensi 7SK cd* sgRNA (5’-GCAGCAACTTAATCAAGCCA-3’) was repurposed from our prior work ^49^. To generate the DCD_v2 A element (*cd*^7SK-v2^, AGG2581), we exchanged the *Hr5-IE1-AmCyan-K10* fluorescent marker for a more restricted *3xP3-ZsGreen-P10* alternative. In the meantime, the DCD_v3 A element (*cd*^U6C-recoded-v2^, AGG2789) plasmid contained an *An. stephensi U6-C cd* gRNA ^59^ (5’-CGCGCGTTAAAATCACACTG-3’), downstream of *An. gambiae* 3’ *cd* rescue (AGAP003502) and *An. gambiae* 3’UTR (AGAP003505). The AGG2789 construct was marked with a *3xP3-ZsGreen-P10* fluorophore. Complete plasmid sequences are available through the following NCBI accession numbers: PZ789392 (AGG2127), PZ789393 (AGG2129), PZ363931 (AGG2481), PQ005639 (AGG1590), PQ005643 (AGG1759), PZ789394 (AGG2581) and PZ789395 (AGG2789).

### Transgenic line establishment

Microinjections into *An. stephensi* embryos were performed as described previously ^60^, whereby the donor and helper plasmids were co-introduced into posterior poles of newly laid embryos under a light microscope (Motic BA41OE series) using a FemtoJet (Calibre Scientific) via quartz capillary needles (QF1007010, Sutter) pre-pulled using the P2000 laser pipette puller (Sutter). The A element *cd*^7SK-v2^ and *cd*^U6C-recoded-v2^ donor constructs were injected alongside a *vasa*-Cas9-expressing helper plasmid (300 ng/μl) to mediate HDR-based knock-ins (Table S3). *PiggyBac* C element *U6-C*-*kh* sgRNA and *U6-C*-3’ *zpg* sgRNA constructs were co-injected with a *piggyBac* transposase-expressing helper plasmid (300 ng/μl) ^61^. Coverslips were rinsed in RO water and placed into Petri dishes in the climate-controlled room until hatching commenced. G_0_ larvae were reared under standard conditions and outcrossed to WT in small pools. Their G_1_ offspring were subsequently screened for fluorescence at late larval stages of development using a Leica MZ165FC microscope (Leica). Marker-positive G_1_ mosquitoes were individually crossed to WT to establish multiple isolines. The site-specific A and B element integrations were validated through PCR and sequencing (Table S4). *PiggyBac* C element *U6-C*-*kh* sgRNA injections produced multiple independent isolines, from which an autosomally linked candidate with abundant G_2_ progeny was selected for downstream analysis.

### Fitness assays

To evaluate the general fitness of our A element *cd*^U6C-recoded-v2^ (AGG2789) and *cd*^7SK-v2^ (AGG2581) strains, we carried out homozygous viability and fertility-fecundity assays. For the former, crosses were established between heterozygous siblings. Their hatched transgenic and non-transgenic offspring (*cd*^U6C-recoded-v2^ n = 167; *cd*^7SK-v2^ n = 536) were monitored throughout the life cycle. In the absence of recessive fitness costs associated with the A element, the proportion of transgenic mosquitoes would remain at ∼75%. Fluorescence was verified for both strains during larval, pupal and adult developmental stages, whilst *cd*^7SK-v2^ pupae and adults were additionally separated by sex.

Sibling crosses of heterozygotes in a 1:1 male: female ratio were likewise established to initiate the fertility-fecundity assays. Once hatched, their progeny were separated by fluorescence intensity using a Biosorter (Union Biometrica). The homozygotes and heterozygotes were reared under standard conditions alongside their marker-negative siblings, which served as controls thereafter. The surviving adults were reciprocally outcrossed to the WT in cohorts of ten, for an equal male: female ratio. This was executed in up to five replicates for each cross type. After bloodfeeding, the fertility-fecundity assay for isolated females was performed using EAgaL plates ^62^. The laid eggs and the corresponding hatched larvae were subsequently counted manually.

### Experimental crosses

Trans-heterozygotes were uniformly generated via uni- or bi-directional pool crosses between heterozygous individuals from the strains of interest. This was conducted with at least 20 males and 20 females. To obtain the F_2_ populations used as benchmarks for homing efficiency, the double- or triple-heterozygous F_1_s were reciprocally outcrossed to the WT strain. The F_2_ cohorts were collected either from the experimental cages directly or from single females isolated in coffee cups after the blood meal. To determine homing rates, the larvae were screened for fluorescence by eye via the Leica MZ165FC microscope. As a default, triple-heterozygotes were obtained via initial crosses between two element strains, followed by subsequent crosses to the third complementary strain.

### Cage trial

The mixed A/C element double-heterozygote and A/B/C element triple-heterozygote F_2_ population served as the starting point for the small-scale cage trials. In triplicate, the triple-heterozygotes were introduced to WT-containing experimental cages at either 15% or 40% frequency for a total of 200 individuals. This was conducted using 1:1 male: female releases. Concurrently, Cas9-lacking A/C element double-heterozygotes were sibling-crossed in biological triplicates as a means of control.

At each generation (F_1_-F_10_), the progeny of the first oviposition from each cage were run through a BioSorter (Union Biometrica). This screening method was employed as all three fluorescent markers could be rapidly co-determined. This also aided in the distinction between heterozygous and homozygous individuals, which cannot be easily distinguished by eye. It is important to note, however, that BioSorter screening can be sensitive to fluctuations in sorting parameters, including gate settings, making it potentially susceptible to systematic error. To minimise this, the gates were manually adjusted at every generation. Duplicate trays, each seeded with 200 early larvae, were randomly dispensed, with one tray serving as a backup. To gather additional data, up to ∼1000 larvae were biosorted without dispensing into trays. The neonates were reared under standard conditions and separated by sex until a minimum of 3 days post-eclosion to ensure equal mating opportunities in the cage environment. Once successfully mated and the first oviposition collected, surviving adults from the previous generation were snap-frozen at -70℃ for downstream molecular analysis. This was repeated for ten consecutive generations, with the final F_10_ larvae additionally screened by eye under a Leica MZ165FC microscope to verify the BioSorter accuracy, whereupon their eye colour was scored as either dark (WT) or red (mutant). As heterozygotes and homozygotes were not distinguishable by eye, mosquitoes were sorted as either marker-negative or marker-positive.

### Molecular analysis of the A and B element loci

The mosquitoes were either individually or in pools of 10-20 homogenised on ice. Genomic DNA (gDNA) from 20 F_1_ and 10 F_3_, F_5_ or WT mosquitoes was extracted using the NucleoSpin Tissue Kit (Macherey-Nagel), whilst gDNA from F_10_ individuals was isolated with the MagMAX CORE Nucleic Acid Purification Kit & KingFisher Flex Purification System (ThermoFisher) as per the instructions provided by the manufacturer. All samples were subjected to a *cd* PCR using Q5 High-Fidelity 2X Master Mix (New England Biolabs) with the LA9563 and LA9564 primers, whereby both WT and transgene fragments were amplified (Table S4). F_10_ gDNA samples were additionally used to amplify the A element using the same primers. The same samples served as templates for *kh* WT and transgene allele PCRs using the LA6496 and LA9604 primer pair (Table S4). F_1_, F_3_ and F_5_ PCR products were visualised on 1% agarose gels and gel-extracted with NucleoSpin Gel and PCR Clean-up Kit (Macherey-Nagel), quantified with NanoDrop One (ThermoFisher) or Qubit Fluorometric Quantification (ThermoFisher) and sequenced via ‘Big’ Premium PCR amplicon sequencing (PlasmidSaurus). F_10_ PCR amplicons were instead purified with AMPure XP (Beckman Coulter) and KingFisher Flex Purification System (ThermoFisher) and quantified via NanoDrop 8-Sample Spectrophotometer. Purified amplicons were subject to library preparation and sequencing by the Genomics Lab at the University of York’s Bioscience Technology Facility. Briefly, amplicons were subject to end preparation and barcoded adapter ligation for library preparation using the Oxford Nanopore Technologies (ONT) native barcode kit v14 (SQK-NBD114.96). Barcoded amplicons were pooled at equimolar ratios prior to adapter ligation and sequencing on an ONT MinION flowcell running MinKNOW software version 25.05.14, with superaccuracy basecalling and barcode demultiplexing performed using Dorado software version 7.9.8. and amplicon-sequenced on a PromethION (Oxford Nanopore) in the Genomics laboratory of the University of York Bioscience Facility.

Sequencing reads of F_1_, F_3_, F_5_ and F_10_ amplicons were analysed using CRISPResso2 [version 2.3.1-foss-2023b] ^63^. All aligned reads with relative abundance exceeding 1% were filtered from the allele frequency data around the respective gRNA recognition sites and subsequently used to calculate the rates of WT, mutated alleles and SNPs using Microsoft Excel. The script for CRISPResso2 and the datasets used for analysis are available in the Source Data File.

### Modelling

We used a discrete-generation, frequency-based population genetics model to simulate gene drive dynamics in cage trial populations. The model was used to track diploid genotype frequencies across multiple loci, incorporating CRISPR-based homing, fitness costs, and stochastic drift. The core framework, described previously ^47^, is summarised here with modifications specific to this study. The DCD system was modelled with three loci: 1) the topmost gRNA-expressing A element with functional (r1) and non-functional (r2) resistance alleles; 2) the middle Cas9-harbouring B element, also with functional (r1) and non-functional (r2) resistance alleles; and 3) the bottom gRNA-expressing C element, inherited in a Mendelian fashion. For the split drive comparison, the A and B element loci carry the gRNA and Cas9 components, respectively. The global autonomous HGD carries a single self-propagating drive element at the A element locus (Fig. 1). Model parameters were fit to the cage trial data, with prioritisation given to using as few free parameters as possible rather than achieving an exact fit. The incorporated homing rate estimates reflected experimental observations. All relevant parameters are summarised in Table 1.

**Table 1.**
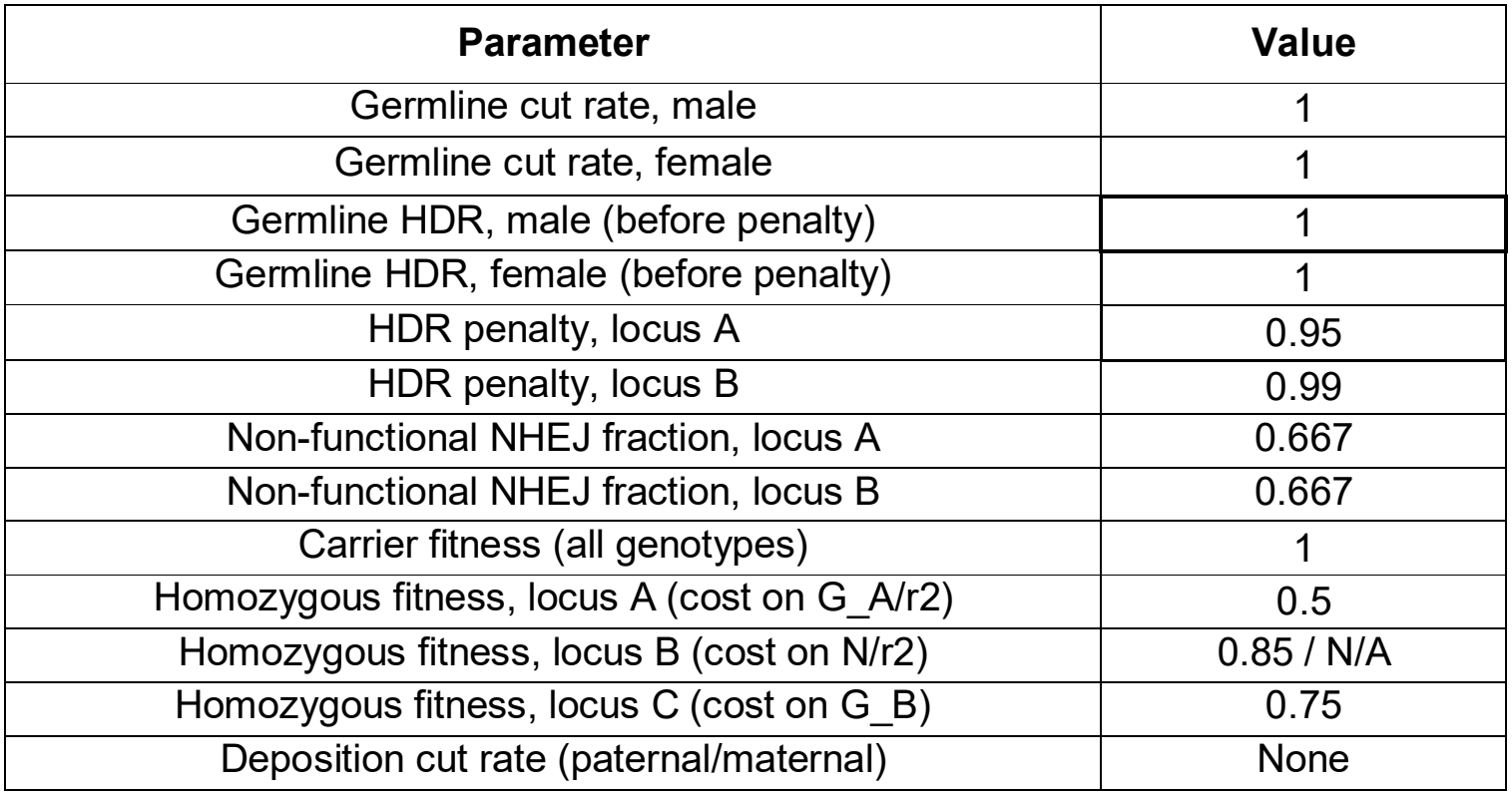
Cage trial model parameters. N/A marks parameters that do not apply to a scenario (e.g. costs at loci absent from that scenario’s construct), and where the applicable scenarios share a single value, it is shown collapsed as value / N/A.

Three cage trial scenarios were simulated, matching the experimental release ratios (Table 2). Each scenario was run for 20 discrete, non-overlapping generations. One deterministic simulation (infinite population) and 50 stochastic replicates were performed per scenario. Stochastic replicates used multinomial sampling at each generation to simulate genetic drift at the specified population size (N = 200).

**Table 2.**
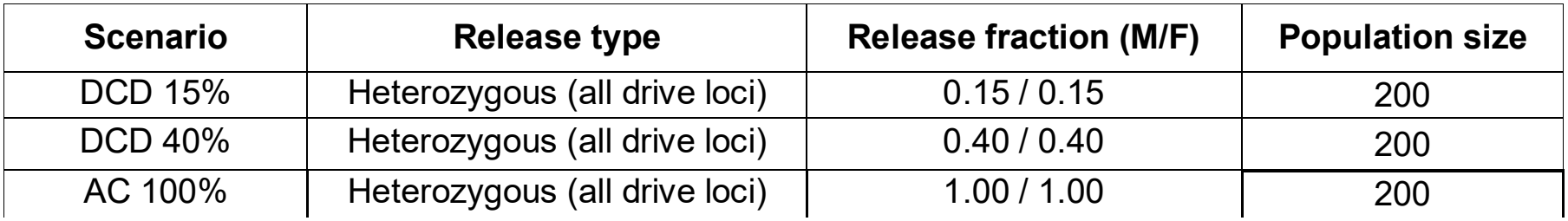
Cage trial model scenarios.

To illustrate how the DCD is self-limiting relative to a standard global homing drive, we simulated a chain of three connected populations linked by back-and-forth migration (1% per generation), all advanced simultaneously. A split drive was included as a second, more stringently limited point of comparison: across the three architectures, the DCD is intermediate, spreading further than the split drive but, unlike the global drive, still declining to low frequency everywhere in the chain rather than fixing. Following the connected-population approach of Verkuijl *et al.* ^47^, the three populations are arranged in a chain, Population 1 ↔ Population 2 ↔ Population 3, with the far end (Population 3) additionally exchanging migrants with the surrounding WT general population. Population 1 received a 50% heterozygous drive release at generation 1 (high release fraction chosen to ensure rapid establishment in the release population so that downstream behaviour reflects migration dynamics rather than release noise); the other populations received no release. Rather than running each population to completion against a fixed migrant source, all populations are advanced one generation in lockstep and migrants are then exchanged at the gamete stage, so that migration is fully reciprocal. For migration rate m = 0.01 and gamete (haploid genotype) frequency vectors h, the exchange is:

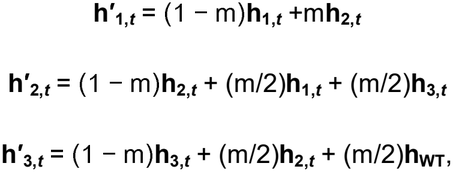

where **h_WT_** is the WT gamete pool. Each population therefore receives a total immigrant fraction m per generation, and the interior connections are reciprocal. Three drive architectures were compared: a standard global homing drive (single locus), a split drive (Cas9 and gRNA on separate loci), and the DCD (three-locus daisy chain). The confinement comparison inherits the project-level defaults in Default_Nuc.csv and Default_Alleles.csv: cut rate and HDR efficiency are set to 1, and the per-locus HDR penalties are 0.95 (locus A) and 0.99 (locus B), giving effective per-generation conversion rates of 95% and 99%, respectively. Locus C in the DCD design carries a non-homing bottom-element gRNA and is inherited in a Mendelian fashion. Two further inherited settings shape these trajectories and are stated here explicitly. First, the same homozygous fitness costs used for the cage trial scenarios apply (Table 1): carrier genotypes are unaffected, while homozygotes for the non-rescuing allele pay a cost of 0.5 at locus A, 0.85 at locus B and 0.75 at locus C. These costs, rather than migration alone, are what drive the eventual decline of the split drive and the DCD in the release population. Second, the confinement Alleles.csv files override the non-functional non-homologous end-joining (NHEJ) fraction to 1 at every locus, so all end-joining repair yields non-functional r2 and no functional r1 resistance arises; this isolates the architectural comparison from resistance-allele dynamics, and differs from the cage trial scenarios, where the fraction is 0.667. As in the underlying recursion, genotype frequencies are tracked relative to a fixed population size, so all three populations are of equal effective size and migration does not depend on local density.

### Figure generation and statistical analysis

Schematics were manually created in Inkscape (version 1.4.2, ebf0e94, 2025-05-08) ^64^. Data were visualised and analysed in R (version 4.5.1) using the RStudio extension (version 2025.09.0+387). The ggplot2 package was used to build graphs ^65^, whilst the emmeans ^66^ and glmmTMB ^67^ packages were utilised for subsequent statistical analyses beyond ANOVA, Fisher’s exact test, and binomial tests. The final figures were assembled in Inkscape thereafter.

### Data Availability

The main manuscript and the supplementary files encompass all data relevant to this study. Plasmid sequences have been deposited at NCBI. The model code is provided in Model/Model Code.R, with default parameter files at Model/Default_*.csv and the publication-specific parameter overrides under Model/Shared Simulations/Publication/Parameter Files/. The simulations are launched by Model/Shared Simulations/Publication/Simulation setup.R, which writes per-scenario outputs into Model/Shared Simulations/Publication/Outcomes/. Analysis.Rmd knits the figures and Simulation_Scenarios.xlsx directly from those outputs. Raw data used for figure generation is included in the Source Data File.

## Acknowledgements

The authors would like to thank the Genomics Laboratory of the Bioscience Technology Facility, University of York, for their assistance with long read amplicon sequencing.

## Author contributions

LA conceptualised the project and procured the funding. JXDA, MAEA and LA directed the research. SANV performed the mathematical modelling. AD, MM, LS, JMA, JTC, EA, JCYL, EG, KN, JS and MLG maintained the mosquitoes, performed crosses, fitness assessments and cage experiments. JXDA and MAEA designed and cloned the constructs. JTC, SD and JMA performed the molecular analysis of cage trial samples, and JCYL processed the sequencing outputs. SD and JXDA wrote the initial draft. All authors read and approved the final manuscript.

## Supplementary Figures

**Fig. S1.**
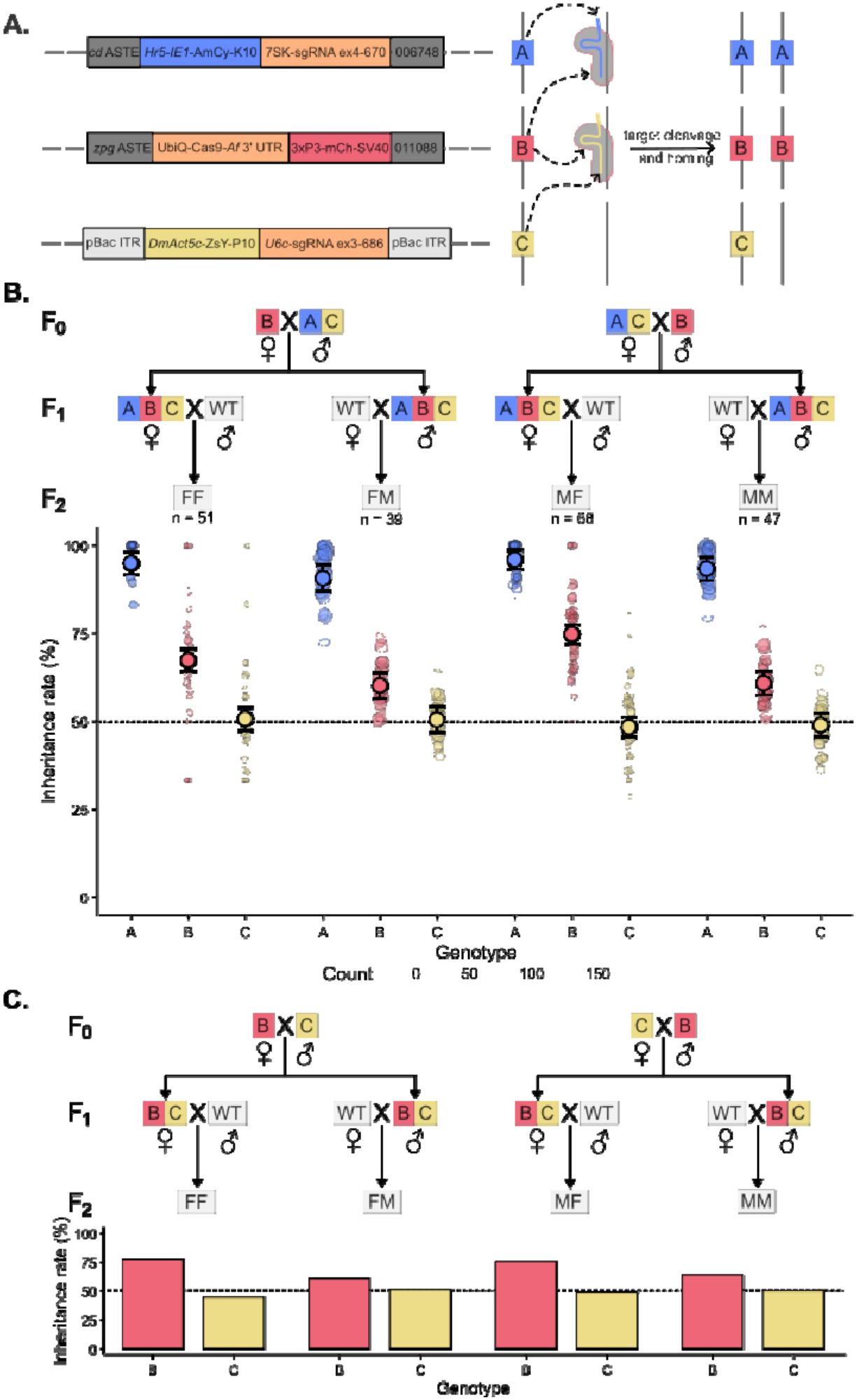
The inheritance of the DCD_v1 elements is indicative of moderate homing rates. **A.** Schematic representation of the DCD_v1 A, B and C elements. **B.** A-(*cd*^7SK^, AGG1759) and C-(*U6-C*-3’ *zpg* sgRNA, AGG2129) element F_0_ trans-heterozygotes were reciprocally crossed with the B element strain (*zpg*^C’Cas9^, AGG1590) to produce F_1_ triple-heterozygotes. These, in turn, were reciprocally outcrossed to the SDA-500 (WT) strain. Phenotypic distributions of F_2_ offspring of the F_1_ triple-heterozygotes are shown as a dot plot. Faint points represent data collected from individual females, whereby the dot size is reflective of A, B or C element carrier population sizes. Larger bold points represent means calculated using a general linear model (GLM), whilst the whiskers represent the respective 95% confidence intervals. **C.** C-(*U6-C*-3’ *zpg* sgRNA, AGG2129) element and B element (*zpg*^C’Cas9^, AGG1590) strains were reciprocally crossed to produce F_1_ double-heterozygotes. These, in turn, were reciprocally outcrossed to the SDA-500 (WT) strain. Phenotypic distributions of F_2_ offspring, collected in pools, are shown as a bar chart.

**Fig. S2.**
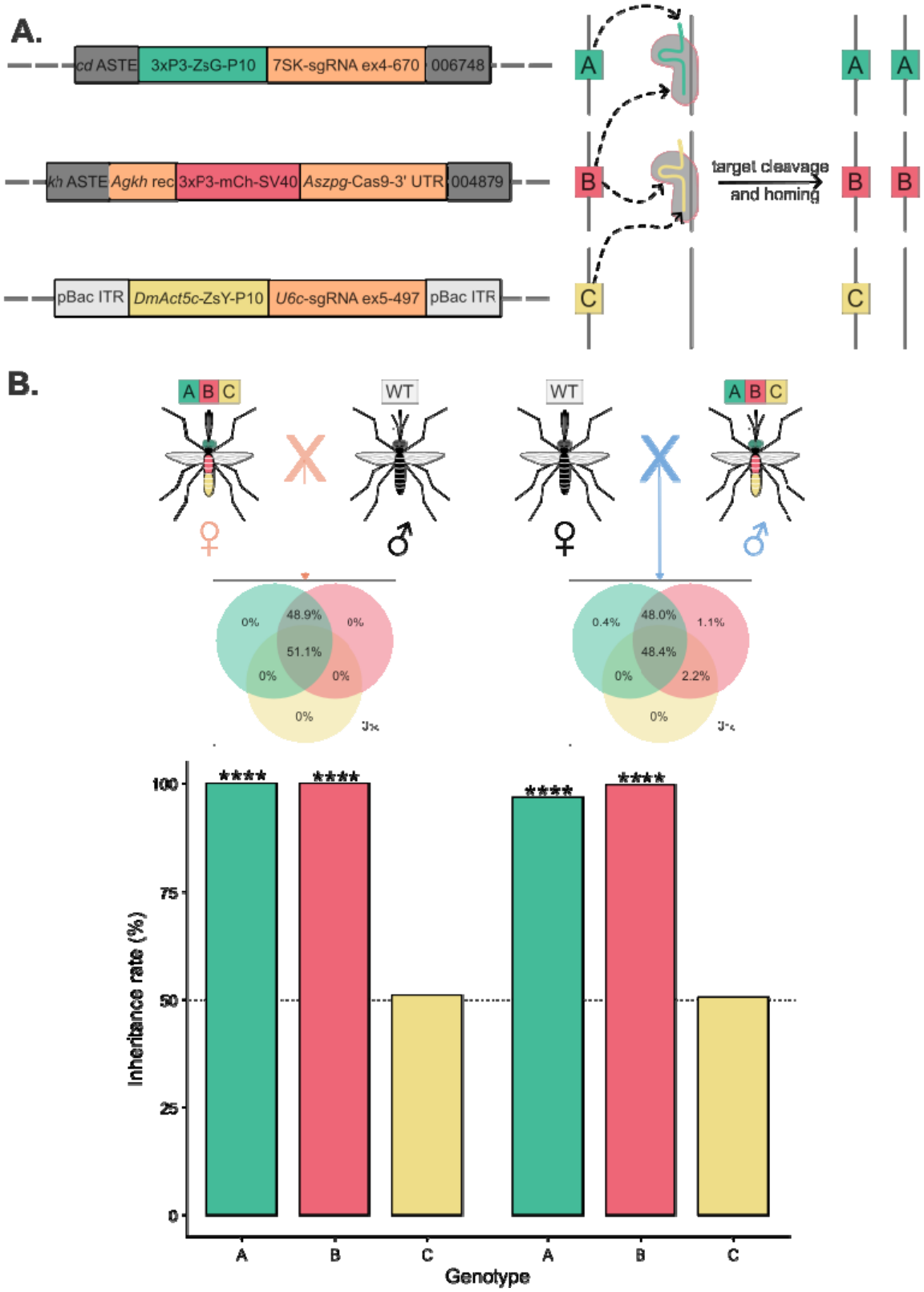
The inheritance of the DCD_v2 elements is indicative of high homing rates. **A.** Schematic representation of the DCD_v2 A, B and C elements. **B.** A-(*cd*^7SK-v2^, AGG2581) and C-(*U6-C*-*kh* sgRNA, AGG2127) element F_0_ trans-heterozygotes were crossed with the B element strain (*kh^zpg^*^-Cas9^, AGG2481) to produce F_1_ triple-heterozygotes. These, in turn, were reciprocally outcrossed to the SDA-500 (WT) strain. Phenotypic distributions of F_2_ offspring, collected in pools, are shown as Venn diagrams and corresponding bar charts. Fisher’s exact test significance of A and B element inheritance against C element inheritance is indicated as follows: *p*<0.0001****.

**Fig. S3.**
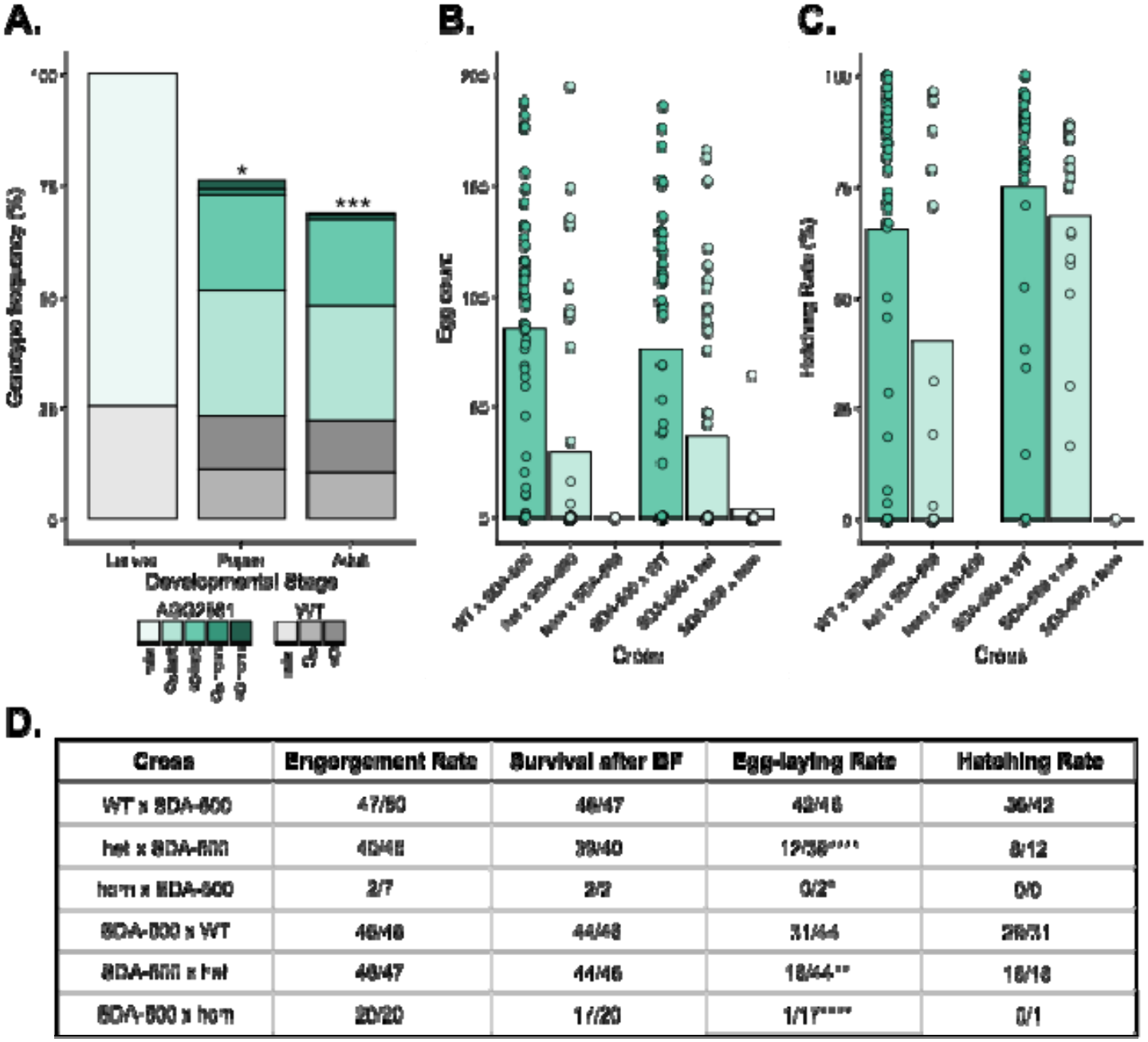
Fitness of the DCD_v2 A element *cd*^7SK-v2^ is reduced. **A.** Homozygous viability of the *cd*^7SK-v2^ (AGG2581) strain was assessed through a pool cross of heterozygous siblings. The survival of the resulting mixed homozygous, heterozygous and non-transgenic (WT) offspring was monitored by sex and genotype. Binomial test significance between observed and expected frequencies of transgenics is indicated as follows: *p*<0.05*, *p*<0.001***. **B-D.** A fertility-fecundity assay was performed using homozygous and heterozygous *cd*^7SK-v2^ (AGG2581) individuals outcrossed to the SDA-500 (WT) strain. Reciprocal crosses of their non-transgenic siblings served as controls. Egg counts (**B**) and corresponding egg-hatching (**C**) rates were recorded for individual females. **B-C.** Points represent egg counts and egg-hatching rates of individual females, whilst bars represent mean values. **D.** Cumulative itemisation of all stages between cross-establishment and egg hatching from the fertility-fecundity assay (female x male). Non-contributing females were removed from each subsequent experimental stage. Statistical significance was established using Fisher’s exact tests against WT controls. Pooled Fisher’s exact test significance against WT is indicated as follows: *p*<0.05*, *p*<0.01**, *p*<0.001***, *p*<0.0001****.

**Fig. S4.**
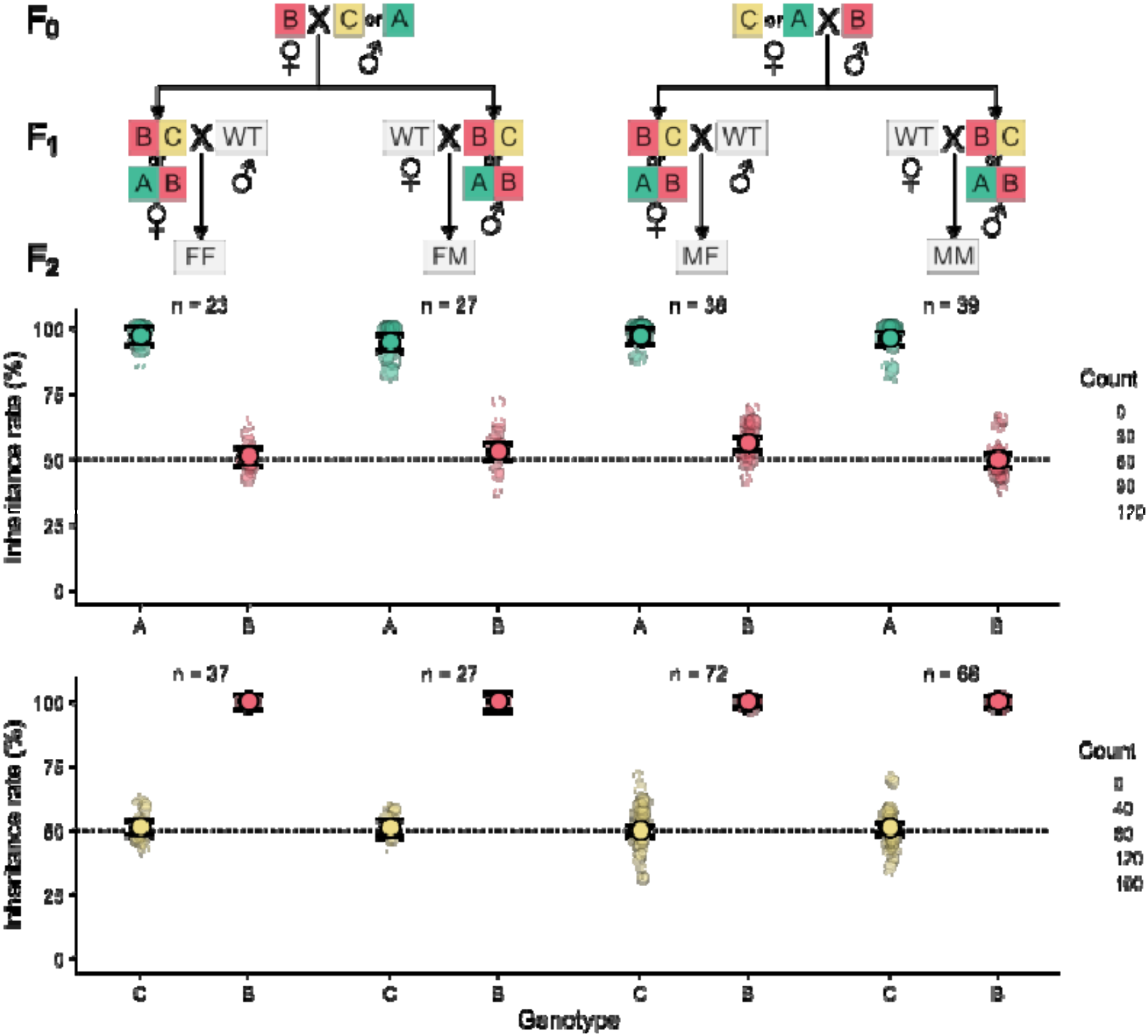
The inheritance of the DCD_v3 elements is indicative of high homing rates. A-(*cd*^U6C-recoded-v2^, AGG2789) or C-(*U6-C*-*kh* sgRNA, AGG2127) element-harbouring mosquitoes were separately reciprocally crossed with the B element strain (*kh^zpg^*^-Cas9^, AGG2481) to produce F_1_ double-heterozygotes. These, in turn, were reciprocally outcrossed to the SDA-500 (WT) strain. Phenotypic distributions of F_2_ offspring of the F_1_ double-heterozygotes are shown as a dot plot. Faint points represent data collected from individual females, whereby the dot size is reflective of A, B or C element carrier population sizes. Larger bold points represent means calculated using a general linear model (GLM), whilst the whiskers represent the respective 95% confidence intervals. Statistical significance was determined using one-way ANOVA for A and B elements in A/B element and B/C element crosses, respectively. No Sidak’s multiple comparisons with *p*<0.05 were detected.

## Supplementary Tables

**Table S1.**
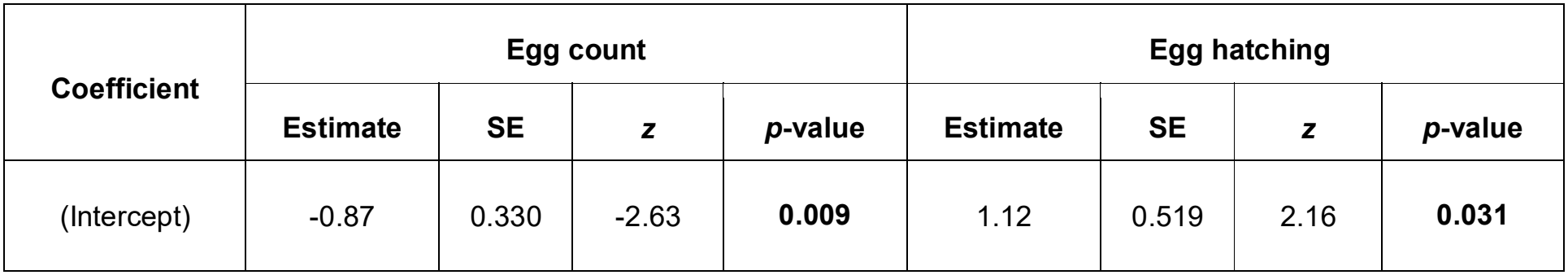
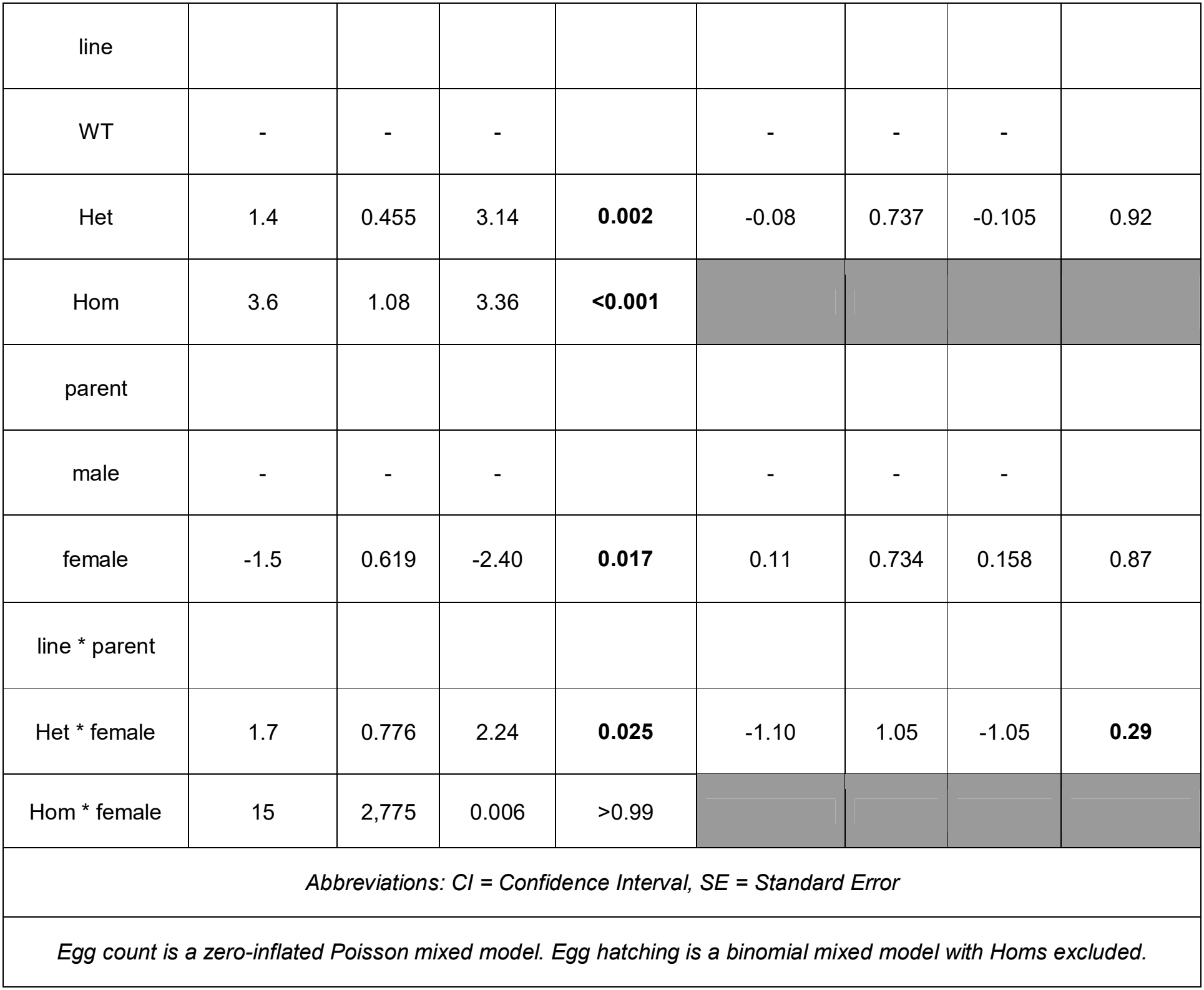
Statistical analysis corresponding to fertility-fecundity assay of the *cd*^7SK-v2^ (AGG2581) A element.

| **Coefficient** | **Egg count** |  |  |  | **Egg hatching** |  |  |  |
|  | **Estimate** | **SE** | ***z*** | ***p*-value** | **Estimate** | **SE** | ***z*** | ***p*-value** |
|---|---|---|---|---|---|---|---|---|
| (Intercept) | -0.87 | 0.330 | -2.63 | **0.009** | 1.12 | 0.519 | 2.16 | **0.031** |
| line |  |  |  |  |  |  |  |  |
| WT | - | - | - |  | - | - | - |  |
| Het | 1.4 | 0.455 | 3.14 | **0.002** | -0.08 | 0.737 | -0.105 | 0.92 |
| Hom | 3.6 | 1.08 | 3.36 | **<0.001** |  |  |  |  |
| parent |  |  |  |  |  |  |  |  |
| male | - | - | - |  | - | - | - |  |
| female | -1.5 | 0.619 | -2.40 | **0.017** | 0.11 | 0.734 | 0.158 | 0.87 |
| line * parent |  |  |  |  |  |  |  |  |
| Het * female | 1.7 | 0.776 | 2.24 | **0.025** | -1.10 | 1.05 | -1.05 | **0.29** |
| Hom * female | 15 | 2,775 | 0.006 | >0.99 |  |  |  |  |

*Abbreviations: CI = Confidence Interval, SE = Standard Error*
*Egg count is a zero-inflated Poisson mixed model. Egg hatching is a binomial mixed model with Homs excluded.*

**Table S2.** Statistical analysis corresponding to fertility-fecundity assay of the *cd*^U6C-recoded-v2^ (AGG2789) A element.

| **Coefficient** | **Egg count** |  |  |  | **Egg hatching** |  |  |  |
|  | **Estimate** | **SE** | ***z*** | ***p*-value** | **Estimate** | **SE** | ***z*** | ***p*-value** |
|---|---|---|---|---|---|---|---|---|
| (Intercept) | -3.1 | 0.723 | -4.28 | **<0.001** | 1.0 | 0.227 | 4.50 | **<0.001** |
| line |  |  |  |  |  |  |  |  |
| WT | - | - | - |  | - | - | - |  |
| Het | 1.3 | 0.847 | 1.57 | 0.12 | 0.44 | 0.322 | 1.35 | 0.18 |
| Hom | 2.4 | 0.799 | 3.00 | **0.003** | -0.04 | 0.323 | -0.131 | 0.90 |
| parent |  |  |  |  |  |  |  |  |
| male | - | - | - |  | - | - | - |  |
| female | 1.4 | 0.849 | 1.71 | 0.088 | 0.39 | 0.323 | 1.22 | 0.22 |
| line * parent |  |  |  |  |  |  |  |  |
| Het * female | -0.95 | 1.03 | -0.927 | 0.35 | -0.30 | -.457 | -0.652 | 0.51 |
| Hom * female | -2.4 | 1.02 | -2.36 | **0.018** | -0.47 | 0.458 | -1.04 | 0.30 |

*Abbreviations: CI = Confidence Interval, SE = Standard Error*
*Egg count is a zero-inflated Poisson mixed model. Egg hatching is a binomial mixed model.*

**Table S3.** Itemisation of the generation of the DCD_v2 and DCD_v3 transgenic lines.

| **Construct name** | **Injection mix components** | **Embryos injected** | **G0 survivors (%)** | **G1s screened** | **Lines established** |
|---|---|---|---|---|---|
| AGG2127 | 300 ng/µl AGG1001<br>500 ng/µl AGG2127 | 1,128 | 67<br>(5.9%) | 6,234 | 4 |
| AGG2481 | 600 ng/µl AGG2481 | 1,940 | 182<br>(7.4%) | 7,582 | 1 |
| AGG2581<br>1<sup>st</sup> injection | 300 ng/µl AGG2735<br>(*vasa*-Cas9)<br>300 ng/µl AGG2581 | 1,867 | 60<br>(3.2%) | 1,402 | n/a |
| AGG2581<br>2<sup>nd</sup> injection | 300 ng/µl AGG2735<br>(*vasa*-Cas9)<br>300 ng/µl AGG2581 | 1,588 | 35<br>(2.2%) | 10,642 | n/a |
| AGG2581<br>3<sup>rd</sup> injection | 300 ng/µl AGG2735<br>(*vasa*-Cas9)<br>300 ng/µl AGG2581 | 588 | 116<br>(19.7%) | 25,103 | 3 |
| AGG2789 | 300 ng/µl AGG2735<br>(*vasa*-Cas9)<br>300 ng/µl AGG2789 | 1,988 | 166<br>(8.4%) | 19,738 | 4 |

**Table S4.**
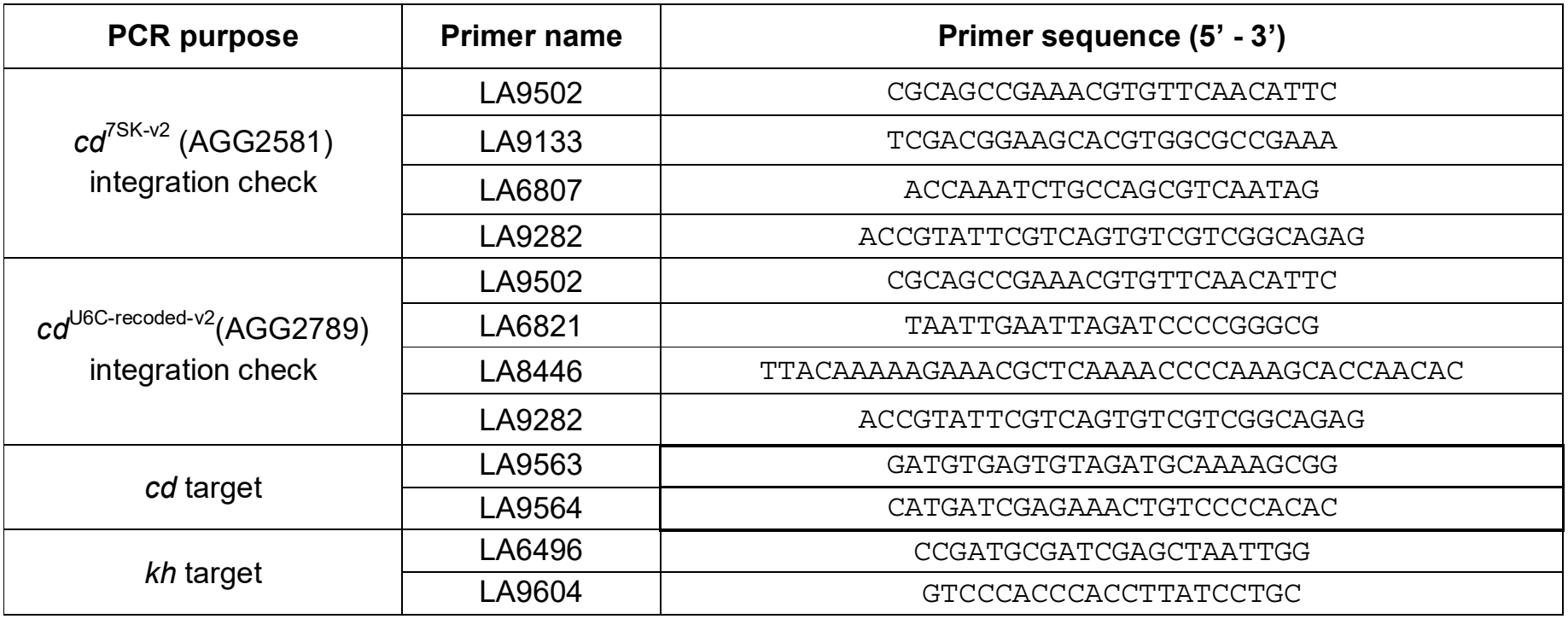
Primer summary.

## References

1. World Health Organization. World Malaria Report 2025: Addressing the Threat of Antimalarial Drug Resistance. (2025).

2. Osoro, C. B. et al. Policy uptake and implementation of the RTS, S/AS01 malaria vaccine in sub-Saharan African countries: status 2 years following the WHO recommendation. BMJ Glob.Health 9, e014719 (2024).

3. World Health Organization. Global Technical Strategy for Malaria 2016–2030. 2021 Update Edition (2021).

4. Tadesse, F. G. et al. *Anopheles stephensi* mosquitoes as vectors of *Plasmodium vivax* and *falciparum*, Horn of Africa, 2019. EID 27, 603 (2021).

5. Sinka, M. E. et al. A new malaria vector in Africa: Predicting the expansion range of Anopheles stephensi and identifying the urban populations at risk. PNAS 117, 24900–24908 (2020).

6. Afrane, Y. A. et al. First detection of *Anopheles stephensi* in Ghana using molecular surveillance. bioRxiv 2023.12.01.569589 (2023).

7. Dennis, T. P. et al. The origin, history, and resistance architecture of an invasive urban malaria mosquito in Africa. Science eadx6925 (2026).

8. Hemming-Schroeder, E. & Ahmed, A. *Anopheles stephensi* in Africa: vector control opportunities for cobreeding *An. stephensi* and *Aedes* arbovirus vectors. Trends Parasitol. 39, 86–90 (2023).

9. Bhatt, S. et al. The effect of malaria control on *Plasmodium falciparum* in Africa between 2000 and 2015. Nature 526, 207–211 (2015).

10. Pluess, B., Tanser, F. C., Lengeler, C. & Sharp, B. L. Indoor residual spraying for preventing malaria. CDSR (2010).

11. Emiru, T. et al. Evidence for a role of *Anopheles stephensi* in the spread of drug-and diagnosis-resistant malaria in Africa. Nat. Med. 29, 3203–3211 (2023).

12. Suh, P. F. et al. Impact of insecticide resistance on malaria vector competence: a literature review. Malar. J. 22, 19 (2023).

13. Aktar, M. W., Sengupta, D. & Chowdhury, A. Impact of pesticides use in agriculture: their benefits and hazards. Interdiscip. Toxicol. 2, 1 (2009).

14. Gill, H. K. & Garg, H. Pesticide: environmental impacts and management strategies. Pestic.-Toxic Asp. 8, 10–5772 (2014).

15. Alphey, L. Genetic control of mosquitoes. Annu. Rev. Entomol. 59, 205–224 (2014).

16. Carvalho, D. O., et al. Suppression of a field population of *Aedes aegypti* in Brazil by sustained release of transgenic male mosquitoes. PLoS NTDs 9, e0003864 (2015).

17. Harris, A. F. et al. Successful suppression of a field mosquito population by sustained release of engineered male mosquitoes. Nat. Biotechnol. 30, 828–830 (2012).

18. Spinner, S. A. et al. New self-sexing *Aedes aegypti* strain eliminates barriers to scalable and sustainable vector control for governments and communities in dengue-prone environments. Front. Bioeng. Biotechnol. 10, 975786 (2022).

19. Burt, A. Site-specific selfish genes as tools for the control and genetic engineering of natural populations. Proc. R. Soc. B: Biol. Sci. 270, 921–928 (2003).

20. Bier, E. Gene drives gaining speed. Nat. Rev. Genet. 23, 5–22 (2022).

21. Windbichler, N. et al. A synthetic homing endonuclease-based gene drive system in the human malaria mosquito. Nature 473, 212–215 (2011).

22. Gantz, V. M. et al. Highly efficient Cas9-mediated gene drive for population modification of the malaria vector mosquito *Anopheles stephensi*. PNAS 112, e6736–e6743 (2015).

23. Hammond, A. et al. A CRISPR-Cas9 gene drive system targeting female reproduction in the malaria mosquito vector *Anopheles gambiae*. Nat. Biotechnol. 34, 78–83 (2016).

24. Alphey, L. S., Crisanti, A., Randazzo, F. & Akbari, O. S. Standardizing the definition of gene drive. PNAS 117, 30864–30867 (2020).

25. Naidoo, K. & Oliver, S. V. Gene drives: an alternative approach to malaria control? Gene Ther. 32, 25–37 (2025).

26. Raban, R. R., Marshall, J. M. & Akbari, O. S. Progress towards engineering gene drives for population control. J. Exp. Biol. 223, jeb208181 (2020).

27. Kyrou, K. et al. A CRISPR–Cas9 gene drive targeting *doublesex* causes complete population suppression in caged *Anopheles gambiae* mosquitoes. Nat. Biotechnol. 36, 1062–1066 (2018).

28. Xu, X. et al. Gene drive-based population suppression in the malaria vector *Anopheles stephensi*. Nat. Commun. 16, 1007 (2025).

29. Carballar-Lejarazú, R., et al. Dual effector population modification gene-drive strains of the African malaria mosquitoes, *Anopheles gambiae* and *Anopheles coluzzii*. PNAS 120, e2221118120 (2023).

30. Hoermann, A. et al. Gene drive mosquitoes can aid malaria elimination by retarding *Plasmodium* sporogonic development. Sci. Adv. 8, eabo1733 (2022).

31. Adolfi, A., et al. Efficient population modification gene-drive rescue system in the malaria mosquito *Anopheles stephensi*. Nat. Commun. 11, 5553 (2020).

32. Hammond, A. et al. Gene-drive suppression of mosquito populations in large cages as a bridge between lab and field. Nat. Commun. 12, 4589 (2021).

33. Verkuijl, S. A. et al. Cross-species meta-analysis reveals determinants of homing gene drive performance. BioRxiv, 2026-02 (2026).

34. Verkuijl, S. A. et al. A suppression-modification gene drive for malaria control targeting the ultra-conserved RNA gene *mir-184*. Nat. Commun. 16, 3923 (2025).

35. Apte, R. A., et al. Eliminating malaria vectors with precision-guided sterile males. PNAS 121, e2312456121 (2024).

36. Li, M. et al. Suppressing mosquito populations with precision guided sterile males. Nat. Commun. 12, 5374 (2021).

37. Mao, W. et al. Scaling malaria interventions: bottlenecks to malaria elimination. *BMJ Glob*. Health 8, e013378 (2023).

38. Vreysen, M. J. et al. The insect pest control laboratory of the joint FAO/IAEA programme: ten years (2010–2020) of research and development, achievements and challenges in support of the sterile insect technique. Insects 12, 346 (2021)

39. Zeng, Q. et al. A standalone incompatible insect technique enables mosquito suppression in the urban subtropics. *Commun*. Biol. 5, 1419 (2022).

40. Devos, Y. et al. Potential use of gene drive modified insects against disease vectors, agricultural pests and invasive species poses new challenges for risk assessment. Crit. Rev. Biotechnol. 42, 254–270 (2022).

41. Noble, C., Adlam, B., Church, G. M., Esvelt, K. M. & Nowak, M. A. Current CRISPR gene drive systems are likely to be highly invasive in wild populations. ELife 7, e33423 (2018).

42. Finda, M. F. et al. Perspectives of African stakeholders on gene drives for malaria control and elimination: a multi-country survey. Malar J. 22, 384 (2023).

43. Finda, M.F. et al. Exploratory conversations with biodiversity-oriented civil society groups on the potential applications of gene drive-modified mosquitoes for malaria control in Tanzania. Transgenic Res. 35, 1 (2026).

44. Hartley, S. et al. Ugandan stakeholder hopes and concerns about gene drive mosquitoes for malaria control: new directions for gene drive risk governance. Malaria J. 20, 149 (2021).

45. Grewelle, R. E. et al. Modeling the efficacy of CRISPR gene drive for snail immunity on schistosomiasis control. PLoS NTDs. 16, e0010894 (2022).

46. Noble, C. et al. Daisy-chain gene drives for the alteration of local populations. PNAS 116, 8275–8282 (2019).

47. Verkuijl, S. A., Anderson, M. A., Alphey, L. & Bonsall, M. B. Daisy-chain gene drives: The role of low cut-rate, resistance mutations, and maternal deposition. PLoS Genet. 18, e1010370 (2022).

48. Guo, J., Chen, W. & Champer, J. Experimental demonstration of daisy chain gene drive and modelling of daisy suppression systems. bioRxiv 2025.09. 20.677490 (2025).

49. Gonzalez, E. et al. Optimization of SgRNA expression with RNA pol III regulatory elements in *Anopheles stephensi*. Sci. Rep. 15, 13408 (2025).

50. Adedeji, E. et al. Optimization of *zpg* Cas9 expression for effective gene drive in *Anopheles stephensi*. In preparation [Personal communication] (2026).

51. Larrosa-Godall, M. et al. Knock-in≠ knock-out: differential fitness effects of *cardinal* mutations in *Anopheles stephensi*. bioRxiv 2026-07 (2026).

52. Carballar-Lejarazú, R., Tushar, T., Pham, T. B. & James, A. A. Cas9-mediated maternal effect and derived resistance alleles in a gene-drive strain of the African malaria vector mosquito, Anopheles gambiae. Genet. 221, iyac055 (2022).

53. Champer, J. et al. Reducing resistance allele formation in CRISPR gene drive. PNAS 115, 5522–5527 (2018).

54. Fuchs, S. et al. Resistance to a CRISPR-based gene drive at an evolutionarily conserved site is revealed by mimicking genotype fixation. PLoS Genet. 17, e1009740 (2021).

55. Hammond, A. M. et al. The creation and selection of mutations resistant to a gene drive over multiple generations in the malaria mosquito. PLoS Genet. 13, e1007039 (2017).

56. Carballar-Lejarazú, R., et al. Next-generation gene drive for population modification of the malaria vector mosquito, Anopheles gambiae. PNAS 117, 22805–22814 (2020).

57. Habtewold, T. et al. Gene-drive-capable mosquitoes suppress patient-derived malaria in Tanzania. Nature 649, 442–448 (2026).

58. Pham, T. B. et al. Experimental population modification of the malaria vector mosquito, *Anopheles stephensi*. PLoS Genet. 15, e1008440 (2019).

59. Larrosa-Godall, M., et al. Integrating multiplexing into confineable gene drives effectively overrides resistance in *Anopheles stephensi*. Nat. Commun. (2026).

60. Larrosa-Godall, M., et al. Challenges in developing a split drive targeting *dsx* for the genetic control of the invasive malaria vector *Anopheles stephensi*. Parasites Vectors 1, 46 (2025).

61. Handler, A. M. & Harrell Ii, R. A. Germline transformation of *Drosophila melanogaster* with the *piggyBac* transposon vector. Insect Mol. Biol. 8, 449–457 (1999).

62. Tsujimoto, H. & Adelman, Z. N. Improved fecundity and fertility assay for Aedes aegypti using 24 well tissue culture plates (EAgaL Plates). JoVE 171, e61232 (2021).

63. Clement, K. et al. CRISPResso2 provides accurate and rapid genome editing sequence analysis. Nat. Biotechnol. 3, 224–226 (2019).

64. Harrington, B. & Engelen, J. Inkscape. http://www.inkscape.org (2004).

65. Wickham, H. Elegant Graphics for Data Analysis (2016).

66. Lenth, R. emmeans: Estimated Marginal Means, aka Least-Squares Means (2023).

67. Brooks, M. E., et al. glmmTMB balances speed and flexibility among packages for zero-inflated generalized linear mixed modeling (2017).

