## Supplementary material for "A daisy-chain gene drive successfully invades cage populations of the urban malaria vector *Anopheles stephensi*": Code files: Analysis.pdf

### DCD Cage Trial — Modelling Figures (Publication Package)

#### Parameter-file readers (drive the dynamic Methods tables)

#### Helper Functions

#### Figure 1: Confinement Comparison

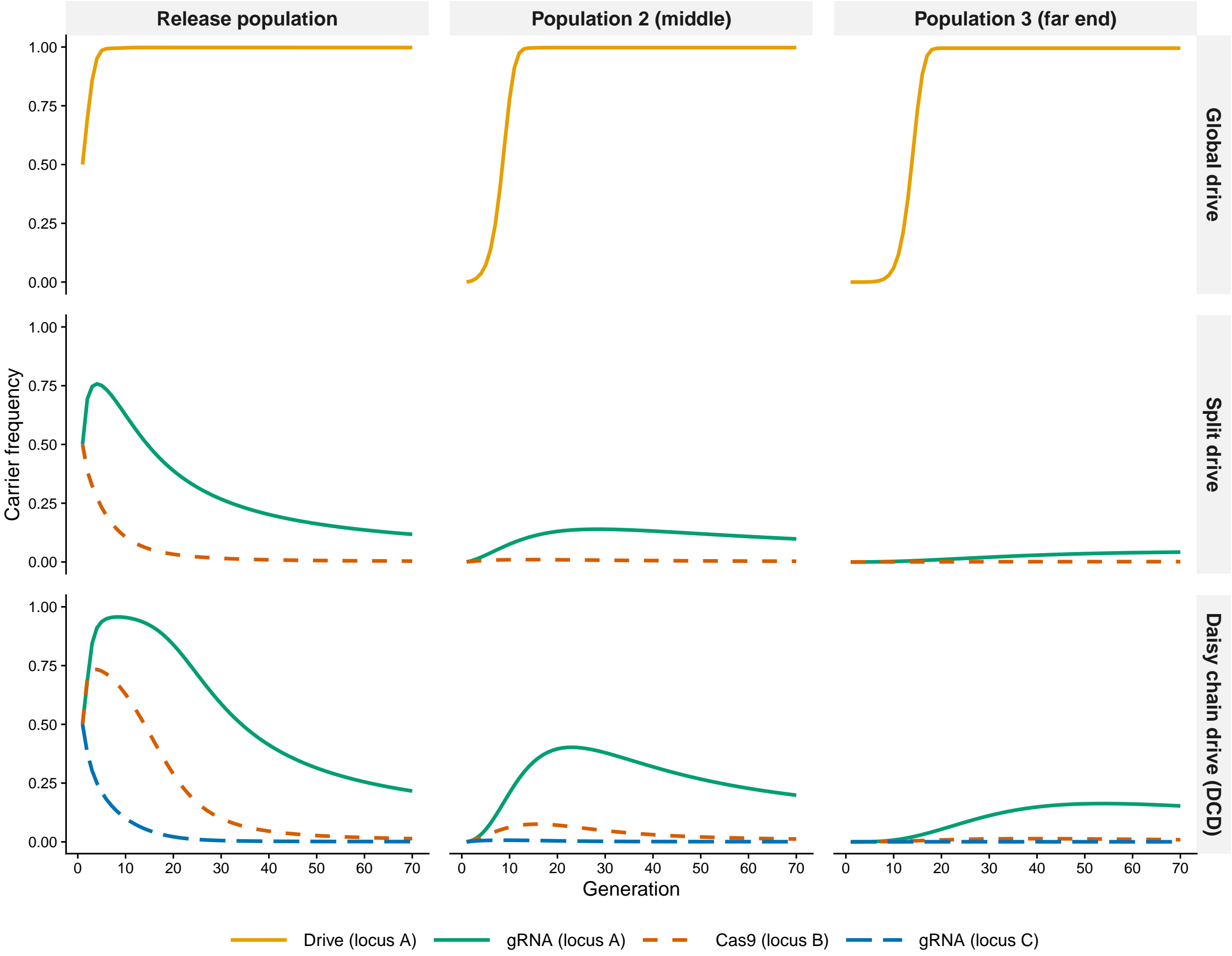

**Figure 1. Drive architecture and spatial confinement.** Simulated carrier frequencies over 70 generations for three gene drive architectures (rows: global drive, split drive, daisy chain drive) seeded into a three-population chain connected by 1% back-and-forth migration each generation (columns: release population, middle population, far-end population). The populations are linked in series (Pop 1 $\leftrightarrow$ Pop 2 $\leftrightarrow$ Pop 3), and the far end (Pop 3) is additionally supplemented with wild-type migrants from the surrounding general population; all populations are simulated simultaneously, with migrants exchanged at the gamete stage every generation. Drive elements are shown with distinct colour and linetype, with one legend key per element shared across architectures: the global drive carries a single Drive element at locus A (orange, solid); the split drive carries a gRNA at locus A (green, solid) and a Cas9 at locus B (red, dashed); and the daisy chain drive (DCD) carries a gRNA at locus A (green, solid), a Cas9 at locus B (red, dashed), and a second gRNA at locus C (blue, long-dash). All architectures were initialised with a 50% heterozygous release into the release population (Pop 1) at generation 1; the other populations received only migrants.

#### Figure 2: Cage Trial Overlays

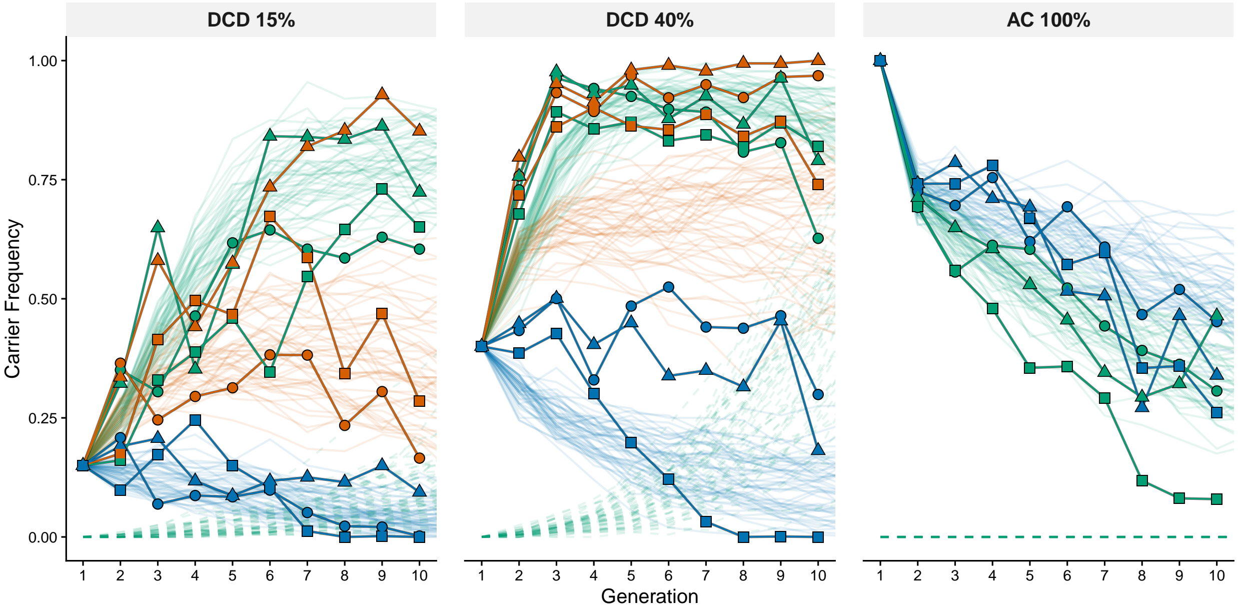

**Figure 2. Fitted simulations versus cage trial data.** Stochastic simulations (50 replicates per scenario, light coloured lines, $N = 200$) of carrier frequency at the top element gRNA locus (locus A, green), the Cas9 locus (locus B, red) and the bottom element gRNA locus (locus C, blue) for three release scenarios (panels left $\rightarrow$ right: DCD 15%, DCD 40%, AC 100%). The drive allele (D) is drawn with solid lines; the locus A r1 resistance allele is overlaid as a dashed green line. No standing r1 was seeded — each population begins free of pre-existing resistance, so the dashed line reflects only r1 alleles generated de novo through non-homologous end-joining during drive conversion. Simulations were fitted to the transgene carrier-frequency data only. Cage trial experimental measurements are overlaid as connected points (one shape per biological replicate). Generations on the x-axis are discrete and non-overlapping.

#### Simulation Scenarios Workbook

`Simulation_Scenarios.xlsx` accompanies the figures as a self-documenting summary of every per-replicate trajectory feeding them. It is written here so that the data underlying the figures and the workbook can never drift out of sync.

### Supplemental: Mathematical Modelling Methods

#### Model Overview

We used a discrete-generation, frequency-based population genetics model to simulate gene drive dynamics in cage trial populations. The model tracks diploid genotype frequencies across multiple loci, incorporating CRISPR-based homing, fitness costs, and stochastic drift. The core framework has been described previously (Verkuijl et al., PLOS Genetics) and is summarised here with modifications specific to this study. The full implementation is provided in `Model/Model Code.R`.

#### Genetic Architecture

The daisy chain drive (DCD) system was modelled with three loci:

- **Locus A** (top element): carries a gRNA, with resistance alleles r1 (functional) and r2 (non-functional)
- **Locus B**: (middle element): carries Cas9, with resistance alleles r1 (functional) and r2 (non-functional)
- **Locus C** (bottom element): carries a second gRNA, inherited in a Mendelian fashion

For the split drive comparison, locus A carries the gRNA and locus B carries Cas9. The global (standard) drive carries a single self-propagating drive element at locus A.

#### Parameter Derivation

Model parameters were fit to the cage trial data, with prioritisation given to using as few free parameters as possible rather than achieving an exact fit. Homing rates were matched to experimental observations.

Table 1: Cage trial model parameters, resolved from the parameter files. Values shown as `x / y / z` differ across DCD 15% / DCD 40% / AC 100%; `N/A` marks parameters that do not apply to a scenario (e.g. costs at loci absent from that scenario's construct), and where the applicable scenarios share a single value it is shown collapsed as `value / N/A`.

| Parameter | Value |
|---|---|
| Germline cut rate, male | 1 |
| Germline cut rate, female | 1 |
| Germline HDR, male (before penalty) | 1 |
| Germline HDR, female (before penalty) | 1 |
| HDR penalty, locus A | 0.95 |
| HDR penalty, locus B | 0.99 |
| Non-functional NHEJ fraction, locus A | 0.667 |
| Non-functional NHEJ fraction, locus B | 0.667 |
| Carrier fitness (all genotypes) | 1 |
| Homozygous fitness, locus A (cost on G_A/r2) | 0.5 |
| Homozygous fitness, locus B (cost on N/r2) | 0.85 / N/A |
| Homozygous fitness, locus C (cost on G_B) | 0.75 |
| Deposition cut rate (paternal/maternal) | None |

Parameters held constant across release scenarios are shown as a single value; values that differ between scenarios are shown as `DCD 15% / DCD 40% / AC 100%`. Parameters that do not apply to a scenario (e.g. a locus that is absent from that scenario's construct) are shown as `N/A`; when the applicable scenarios share a single value the row is collapsed to `value / N/A`.

#### Simulation Setup

Three cage trial scenarios were simulated, matching the experimental release ratios:

| Scenario | Release type | Release fraction (M/F) | Population size |
|---|---|---|---|
| DCD 15% | Heterozygous (all drive loci) | 0.15 / 0.15 | 200 |
| DCD 40% | Heterozygous (all drive loci) | 0.40 / 0.40 | 200 |
| AC 100% | Heterozygous (all drive loci) | 1.00 / 1.00 | 200 |

Each scenario was run for 20 discrete, non-overlapping generations; Figure 2 shows the first 10, the generations spanned by the cage trial measurements. One deterministic simulation (infinite population) and 50 stochastic replicates were performed per scenario. Stochastic replicates used multinomial sampling at each generation to simulate genetic drift at the specified population size (N = 200).

#### Resistance alleles

No standing (pre-existing) r1 resistance was seeded in any scenario: every population begins free of functional resistance, and each scenario's `Release.csv` supplies a single drive release. All r1 alleles appearing in the simulations are therefore generated de novo during drive conversion, as the functional fraction of non-homologous end-joining repair (a non-functional NHEJ fraction of 0.667 at loci A and B, i.e. one third of end-joining events yield a functional r1 allele; see Table 1). The model was fitted to the transgene carrier-frequency data only, which is all the cage trial measured — no r1 frequencies were used as fitting targets.

#### Confinement Comparison

To illustrate how the DCD is self-limiting relative to a standard global homing drive, we simulated a chain of three connected populations linked by back-and-forth migration (1% per generation), all advanced simultaneously. A split drive was included as a second, more stringently limited point of comparison: across the three architectures the DCD is intermediate, spreading further than the split drive but, unlike the global drive, still declining to low frequency everywhere in the chain rather than fixing. Following the connected-population approach of Verkuijl et al. (2022), the three populations are arranged in a chain, Population 1 ↔ Population 2 ↔ Population 3, with the far end (Population 3) additionally exchanging migrants with the surrounding wild-type general population. Population 1 received a 50% heterozygous drive release at generation 1 (high release fraction chosen to ensure rapid establishment in the release population so that downstream behaviour reflects migration dynamics rather than release noise); the other populations received no release. Rather than running each population to completion against a fixed migrant source, all populations are advanced one generation in lockstep and migrants are then exchanged at the gamete stage, so that migration is fully reciprocal. For migration rate $m = 0.01$ and gamete (haploid genotype) frequency vectors $\mathbf{h}$, the exchange is

$$
\begin{aligned}
\mathbf{h}'_{1,t} &= (1-m)\,\mathbf{h}_{1,t} + m\,\mathbf{h}_{2,t} \\
\mathbf{h}'_{2,t} &= (1-m)\,\mathbf{h}_{2,t} + \tfrac{m}{2}\,\mathbf{h}_{1,t} + \tfrac{m}{2}\,\mathbf{h}_{3,t} \\
\mathbf{h}'_{3,t} &= (1-m)\,\mathbf{h}_{3,t} + \tfrac{m}{2}\,\mathbf{h}_{2,t} + \tfrac{m}{2}\,\mathbf{h}_{\mathrm{WT}}
\end{aligned}
$$
