## Supplementary material for "A daisy-chain gene drive successfully invades cage populations of the urban malaria vector *Anopheles stephensi*": Code files: Daisy drive.R

```
Experiment,Replicate,Generation,Type,Percentage,Category,Sum
DCD40,51,1,AA,0.4,AC51AA,AC51
DCD40,51,2,AA,0.7287,AC51AA,AC51
DCD40,51,3,AA,0.9632,AC51AA,AC51
DCD40,51,4,AA,0.9416,AC51AA,AC51
DCD40,51,5,AA,0.9248,AC51AA,AC51
DCD40,51,6,AA,0.8981,AC51AA,AC51
DCD40,51,7,AA,0.8919,AC51AA,AC51
DCD40,51,8,AA,0.8079,AC51AA,AC51
DCD40,51,9,AA,0.8276,AC51AA,AC51
DCD40,51,10,AA,0.6269,AC51AA,AC51
DCD40,51,1,BB,0.4,AC51BB,AC51
DCD40,51,2,BB,0.7579,AC51BB,AC51
DCD40,51,3,BB,0.9326,AC51BB,AC51
DCD40,51,4,BB,0.8931,AC51BB,AC51
DCD40,51,5,BB,0.9683,AC51BB,AC51
DCD40,51,6,BB,0.9219,AC51BB,AC51
DCD40,51,7,BB,0.9495,AC51BB,AC51
DCD40,51,8,BB,0.9225,AC51BB,AC51
DCD40,51,9,BB,0.9655,AC51BB,AC51
DCD40,51,10,BB,0.9683,AC51BB,AC51
DCD40,51,1,CC,0.4,AC51CC,AC51
DCD40,51,2,CC,0.4333,AC51CC,AC51
DCD40,51,3,CC,0.5005,AC51CC,AC51
DCD40,51,4,CC,0.3297,AC51CC,AC51
DCD40,51,5,CC,0.4847,AC51CC,AC51
DCD40,51,6,CC,0.5246,AC51CC,AC51
DCD40,51,7,CC,0.4407,AC51CC,AC51
DCD40,51,8,CC,0.4382,AC51CC,AC51
DCD40,51,9,CC,0.4644,AC51CC,AC51
DCD40,51,10,CC,0.2991,AC51CC,AC51
DCD40,52,1,AA,0.4,AC52AA,AC52
DCD40,52,2,AA,0.7572,AC52AA,AC52
DCD40,52,3,AA,0.9763,AC52AA,AC52
DCD40,52,4,AA,0.9306,AC52AA,AC52
DCD40,52,5,AA,0.9484,AC52AA,AC52
DCD40,52,6,AA,0.878,AC52AA,AC52
DCD40,52,7,AA,0.9258,AC52AA,AC52
DCD40,52,8,AA,0.8663,AC52AA,AC52
DCD40,52,9,AA,0.963,AC52AA,AC52
DCD40,52,10,AA,0.7901,AC52AA,AC52
DCD40,52,1,BB,0.4,AC52BB,AC52
DCD40,52,2,BB,0.7972,AC52BB,AC52
DCD40,52,3,BB,0.9516,AC52BB,AC52
DCD40,52,4,BB,0.9132,AC52BB,AC52
DCD40,52,5,BB,0.9802,AC52BB,AC52
DCD40,52,6,BB,0.99,AC52BB,AC52
DCD40,52,7,BB,0.9778,AC52BB,AC52
DCD40,52,8,BB,0.9942,AC52BB,AC52
DCD40,52,9,BB,0.994,AC52BB,AC52
DCD40,52,10,BB,1,AC52BB,AC52
DCD40,52,1,CC,0.4,AC52CC,AC52
DCD40,52,2,CC,0.4479,AC52CC,AC52
DCD40,52,3,CC,0.501,AC52CC,AC52
DCD40,52,4,CC,0.4038,AC52CC,AC52
DCD40,52,5,CC,0.4494,AC52CC,AC52
DCD40,52,6,CC,0.338,AC52CC,AC52
DCD40,52,7,CC,0.3496,AC52CC,AC52
DCD40,52,8,CC,0.3151,AC52CC,AC52
DCD40,52,9,CC,0.4535,AC52CC,AC52
DCD40,52,10,CC,0.1813,AC52CC,AC52
DCD40,53,1,AA,0.4,AC53AA,AC53
DCD40,53,2,AA,0.6781,AC53AA,AC53
DCD40,53,3,AA,0.8927,AC53AA,AC53
DCD40,53,4,AA,0.8563,AC53AA,AC53
DCD40,53,5,AA,0.8709,AC53AA,AC53
DCD40,53,6,AA,0.8318,AC53AA,AC53
DCD40,53,7,AA,0.8437,AC53AA,AC53
DCD40,53,8,AA,0.8193,AC53AA,AC53
DCD40,53,9,AA,0.8697,AC53AA,AC53
DCD40,53,10,AA,0.82,AC53AA,AC53
DCD40,53,1,BB,0.4,AC53BB,AC53
DCD40,53,2,BB,0.7182,AC53BB,AC53
DCD40,53,3,BB,0.8607,AC53BB,AC53
DCD40,53,4,BB,0.9012,AC53BB,AC53
DCD40,53,5,BB,0.863,AC53BB,AC53
DCD40,53,6,BB,0.8547,AC53BB,AC53
DCD40,53,7,BB,0.8876,AC53BB,AC53
DCD40,53,8,BB,0.8409,AC53BB,AC53
DCD40,53,9,BB,0.8726,AC53BB,AC53
DCD40,53,10,BB,0.7403,AC53BB,AC53
DCD40,53,1,CC,0.4,AC53CC,AC53
DCD40,53,2,CC,0.3859,AC53CC,AC53
DCD40,53,3,CC,0.4272,AC53CC,AC53
DCD40,53,4,CC,0.3014,AC53CC,AC53
DCD40,53,5,CC,0.1976,AC53CC,AC53
DCD40,53,6,CC,0.1214,AC53CC,AC53
DCD40,53,7,CC,0.0321,AC53CC,AC53
DCD40,53,8,CC,0,AC53CC,AC53
DCD40,53,9,CC,0.001,AC53CC,AC53
DCD40,53,10,CC,0,AC53CC,AC53
```
